# Recapitulation of the Alzheimer’s disease trajectory in marmosets with PSEN1 mutations reveals preserved cognitive function in the presence of early amyloid-beta accumulation

**DOI:** 10.64898/2026.12.21.775799

**Authors:** Lauren Bailey, Laurel Dieckhaus, Rebecca Bhik-Ghanie, Takeshi Murai, Leila Letica, Lauren Mongeau, Vinicius P. Campos, Ryan Dyer, Abbey Setlik, Duc Duong, Diego Szczupak, David Schaeffer, Lauren K Hayrynen Schaeffer, Tingting Zhang, Annat Haber, Catrina Spruce, Seung-Kwon Ha, Gregg E Homanics, Nicholas T Seyfried, Gregory W Carter, Afonso C Silva, Stacey J Sukoff Rizzo

## Abstract

**INTRODUCTION:** Fundamental questions remain about the key mechanisms that initiate Alzheimer’s disease (AD), the factors that promote its progression, and the relationship with cognitive impairment. Although current therapeutic interventions are successful at clearing amyloid plaques, they fail to prevent cognitive decline. Here we report the study of primates with genetic risk for familial AD that are studied from birth to reveal mechanisms independent of amyloid progression that may underlie cognitive symptoms with aging and disease.

**METHOD:** Male and female marmosets carrying the PSEN1 C410Y mutation and non-carrier wildtype (WT) controls underwent longitudinal lifespan assessment beginning from the first postnatal week including developmental assessments, blood collections for plasma biomarkers including amyloid beta (Aβ), structural MRI and FDG-PET and PiB PET, and a comprehensive longitudinal battery of cognitive assessments capturing domains of learning, attention, spatial working memory, and recognition memory. Aβ+ individuals were enrolled in a trial of Lecanemab to evaluate the pharmacokinetic/pharmacodynamic relationship and potential side effects, including ARIA.

**RESULTS:** Plasma Aβ42:40 was significantly elevated in PSEN1 mutation carriers as early as infancy, which peaked into adulthood. Reductions in plasma Aβ42:40 with aging trajectories in PSEN1 mutation carriers corresponded with increased 11C-PiB retention in line with human PSEN1 mutation carriers. The early elevation in plasma Aβ was also associated with a reduction in synaptic and neuronal plasma biomarkers throughout infancy and adolescence. Despite amyloid accumulation, cognitive function remained intact from adolescence into adulthood. Treatment with Lecanemab aligned with the clinical PK/PD with early presentation of ARIA that was resolved with treatment cessation.

**DISCUSSION:** These studies emphasize the importance of PSEN1 marmosets for investigating mechanisms independent of amyloid that may contribute to disease and for as important models for predicting treatment efficacy and side effects of potential novel therapeutics.

## INTRODUCTION

Alzheimer’s disease presents with a prolonged prodromal period throughout aging prior to the onset of cognitive symptoms during which quantifiable changes in blood and CSF amyloid beta (Aβ), hyperphosphorylated tau and neurodegenerative biomarkers [1–4] coincide with progressive brain amyloid accumulation [2–3, 5–8]. Once disease is imminent, both sporadic LOAD and familial autosomal early onset AD (EOAD) follow similar trajectories of disease progression [9]. Despite aging as the primary common risk factor, the molecular and cellular events that drive inception and progression of LOAD and EOAD are likely different with cognitive decline as a common consequence [10–11]. Regardless, it is clear the disease process begins well before the emergence of frank pathology and cognitive decline, highlighting a critical window for investigating the earliest possible mechanisms that initiate the biochemical cascade of AD and the relationship with cognitive function. A major challenge has been the inability to study the earliest divergence towards AD progression, including those with familial risk genes over the full course of the lifespan prior to any symptom onset. Even with highly heritable autosomal dominant AD mutations such as PSEN1, the earliest age that mutation carriers have been studied is reported to be 8-9 years [12] when plasma amyloid is already increasing, indicating that disease processes both related to amyloid overexpression and independent of amyloid are already underway. It is of great interest therefore to have a model that recapitulates the human disease trajectory and can be studied as early as possible. We recently reported the successful development of a non-human primate model carrying a C410Y point mutation in the PSEN1 gene as part of the NIA-funded Marmosets as Research Models for Alzheimer’s disease (MARMO-AD) consortium, highlighting the potential of this model to capture the earliest primate-specific mechanisms that contribute to the molecular and cellular root causes of AD. The present studies extend the characterization of PSEN1 mutation carrier marmosets which recapitulates the disease trajectory of early onset AD, investigate mechanisms which may precede amyloid accumulation in brain and this relationship with cognitive function, and validate the model for demonstrating predictive validity for therapeutic interventions.

## METHODS

### Subjects

All animal procedures complied with state and federal laws, were approved by the University of Pittsburgh Institutional Animal Care and Use Committee (IACUC), and followed the Guide for the Care and Use of Laboratory Animals. Genetically heterogenous, outbred male and female common marmosets (*Callithrix jacchus*) were enrolled. Each targeted-mutation carrier was paired with an age- and sex-matched non-carrier wildtype (WT) control, matched as closely as possible for litter size and birthweight. Genotype was determined from postnatal hair plucks [13] and confirmed by fibroblast genotyping. Study design followed ARRIVE guidelines.

### Longitudinal Assessment Battery

As shown in Fig. 1A, behavioral assessments during the first postnatal week (PNW) and conducted weekly through 12 weeks of age or until developmental milestones were met [13]. Blood collection began at 6 weeks and continued every 6 months, aligned with birthdates. At approximately 6 months, animals began touchscreen training following acclimation to the testing chamber [14–16]. Training occurred typically Monday-Friday, with sessions limited to 30 minutes once per day.

**Figure 1.**
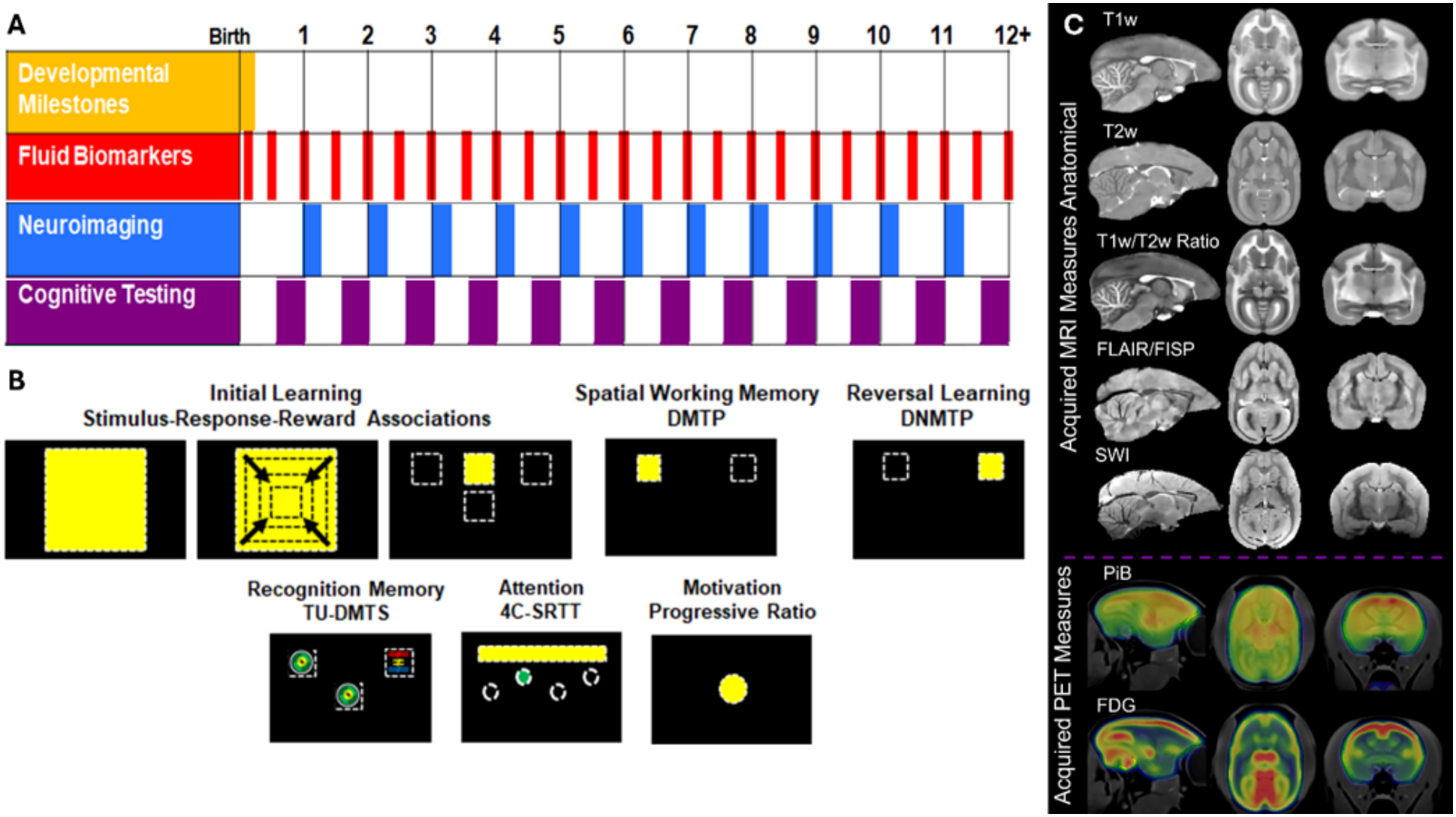
Marmoset phenotyping battery overview. A) Experimental timeline for marmosets studied from birth through 12 weeks of age to evaluate developmental trajectories. Beginning from 6 weeks of age and at 6-month intervals blood is analyzed for plasma biomarkers with annual neuroimaging assessments and cognitive training beginning in adolescence with annual longitudinal assessments, B) cognitive testing battery, and C) Neuroimaging battery, showing representative sagittal, axial, and coronal views of anatomical MRI (T1-weighted [T1w], T2-weighted [T2w], T1w/T2w ratio, FLAIR/FISP, and susceptibility-weighted imaging [SWI]) and PET (11C-Pittsburgh compound B [PiB] for amyloid deposition; 18F-fluorodeoxyglucose [FDG] for glucose metabolism).

### General Activity

Nanowatch Mini devices (CamNtech Ltd.) attached to neck collars and continuously recorded activity over 3-4 weeks. Daily mean activity counts ± st.dev. were calculated during uninterrupted peak activity period (6-7pm).

### Cognitive testing battery

Following touchscreen acclimation, animals learned to respond to stimuli for preferred food rewards without food or water restriction [14]. After meeting pre-defined stimulus-response-reward acquisition criteria, subjects progressed through the following tasks:

#### Spatial Navigation

The Valley apparatus assessed egocentric spatial navigation and fine motor performance. Animals retrieved preferred food rewards from ascending steps on either side of the apparatus [14]. Spatial navigation accuracy was measured by successful forelimb navigation through the Valley panel to retrieve rewards.

#### Delayed Matching and Non-Matching to Position (DMTP/DNMTP)

These tasks assessed spatial learning, working memory, and cognitive flexibility [46]. Each included a sample phase, presenting the stimulus on either the left or right side of the screen, followed by a choice phase presenting stimuli on both sides. Animals were rewarded for selecting the same location in DMTP or the opposite location in DNMTP. Advancement required ≥80% accuracy for two consecutive days; DNNTMP began after DMTP completion. Following DNMTP acquisition, delays increased progressively (3, 4.5, 6, 9, and 12s) until accuracy decreased 20% from baseline. Errors to criterion (ETC) quantified spatial learning ability, while the difference between DNMTP and DMTP ETC assessed cognitive flexibility. Working memory threshold was defined as the last delay associated with a 20% reduction from baseline accuracy.

#### Progressive ratio task of motivation

Motivation was assessed over two consecutive days by progressively increasing response requirements per reward [14]. Breakpoint was defined as the final completed ratio before session termination or a 2-minute period without responding.

#### Four-Choice Serial Reaction Time Task of Attention (4CSRTT)

Attention, impulsivity, and processing speed were assessed using randomized delays (1-3), followed by stimulus presentation in one of four locations for randomized durations (3, 2, 1.5, 1, 0.75, or 0.5 seconds) [14]. Responses to non-target locations were classified as incorrect, no responses as omissions, and responses during the delay as premature. Response latency measured processing speed; percentages of correct, incorrect, omitted, and premature responses were calculated for each stimulus duration.

#### Trial unique delayed matching to sample task of recognition memory

Recognition memory was initially trained using multicolored sample stimuli followed by a choice between an identical and a novel stimulus. Following acquisition, animals completed trial-unique matching-to-sample (TUMS) testing using novel sample and choice stimuli. Delays progressively increased across testing days (3, 4.5, 6, 9, 12s) until accuracy declined 20% from baseline. This established an individual delay threshold for comparison across longitudinal assessments.

### Blood based Biomarker assessments

Blood was collected in EDTA-coated tubes from the saphenous vein (infants) or femoral vein (adults), centrifuged at 4°C for 10 min x >10,000 RPM, and stored at −80°C [13]. Plasma Aβ40 and Aβ42 were measured using multiplex ELISA (MSD Aβ peptide panel 4G8; Cat # K15199G; MesoScale Discovery). GFAP, NfL, and total tau were measured using the MSD S-PLEX neurology panel ELISA (Cat#K15639S), following manufacturer protocols.

Nucleic acid-Linked Immuno-Sandwich Assay (NULISA; Alamar) analyses were conducted at Emory University School of Medicine (Atlanta, GA). Thawed plasma samples were centrifuged at 2,200 x g for 10 minutes, plated in 96-well plates, and analyzed using NULISAseq™ CNS Disease Panel 120 (#800104). Protein abundances were quantified as NULISA Protein Quantification (NPQ) relative abundances following manufacturer’s analytical protocols. After assessing limit of detectability (LOD) for each protein using negative control samples, we found 57 proteins quantifiable above LOD in greater than 50% of samples. These correspond to protein targets measurable on the human-based protein panel.

### Neuroimaging

Under isoflurane anesthesia, animals underwent PET/CT imaging using a Bruker Si-78 system after injection of 18.5 MBq of [¹¹C]-PiB, followed by [¹⁸F]-FDG. SUV was averaged over 20–35 min (PiB) and 30–40 min (FDG). Anatomical MRI was acquired at 9.4 T using a 3D T1-weighted MPRAGE (0.25 mm isotropic) for volumetry and registration. Full protocols are in the Supplementary Methods. Representative images of each scan type are shown in Fig. 1C. Scanner hardware, acquisition parameters, and animal preparation are detailed in the Supplementary Methods.

#### Image processing

T1-weighted images were denoised (BM4D; [17]), bias-field corrected (N4; [18]), brain-extracted, and registered to the Marmoset Brain Mapping template (MBM v3.0.1; [19]) with ANTs [20]. PET images were registered to individual CT scans and carried into template space through the CT-to-template transform. SUV was expressed relative to the cerebellum (SUVRcb), chosen because it did not correlate with age (Supplemental Fig. 5). Only pre-treatment scans were analyzed for animals that later entered a treatment study.

#### Regions of interest

The MBM atlases [19] were combined into 13 ROIs defined from anatomy and size: four global (whole brain, cortical grey matter, subcortical grey matter, brainstem) and nine regional (frontal, temporal, parietal, occipital and insular cortex; thalamus; hypothalamus; amygdala–hippocampal formation; basal ganglia), left and right combined (Supplementary Table 3). MRI volumes were measured in native space; PET SUVRcb in template space.

#### Analysis

For PET (PiB: 68 scans, 44 animals; FDG: [57 scans, 39 animals]), SUVRcb in each ROI was regressed on age (centred), genotype and their interaction, with standard errors clustered by animal; the age × genotype interaction as the primary test. For MRI, regional volumes (% of brain volume) were analysed with linear mixed-effects models (random intercept per animal, restricted maximum likelihood), and the primary contrast was genotype × within-subject age.

### Lecanemab Treatment

Treatment enrollment followed clinical trial criteria requiring amyloid positive biomarker status [21]. Three animals with positive baseline ¹¹C-PiB PET scans were included: a female PSEN1 carrier (3.6 years), and two male non-carriers (3.6 and 3 years).

Lecanemab (Leqembi; LEC) was administered subcutaneously weekly at allometrically scaled doses to achieve plasma exposures comparable to the clinical regimen [22] and guided by pharmacokinetic sampling (Supplementary Methods; Supplementary Table 8). Baseline and post-treatment outcome measures included cognitive, behavioral, plasma Aβ, ¹¹C-PiB PET and pre-planned MRI measures to evaluate the potential for amyloid-related imaging abnormalities (ARIA).

### Statistical analysis

Mendelian inheritance of the C410Y mutation was assessed using a chi-square goodness-of-fit test. Longitudinal plasma Aβ40, Aβ42, and Aβ42:40 ratios were compared between genotypes using mixed-model repeated-measures ANOVA. Cognitive outcomes were similarly analyzed for genotype and repeated testing, with Bonferroni-corrected post-hoc comparison utilized when appropriate. LEC outcomes were evaluated using within-subject comparisons against pretreatment baselines to minimize sample size.

PK/PD analyses compared trough plasma cncentratiosn with samples collected at 24-hour intervals following weekl dosing to estimate maximum concentration (Cmax), time to maximum concentration (Tmax), and elimination half-life (T1/2). Plasma drug exposure was measured using parallel reaction monitoring (PRM) mass-spectrometry.

NULUSA NPQ values for the 57 detectable proteins were analyzed using a mixed effects model on NPQ values for each of the 57 detectable proteins, with a random intercept for each animal and fixed effects for sex, age, genotype, and experimental plate. Calculations were performed using the lmer() function and the R/lme4 library with p-values estimated from t-statistics for each fixed effect.

## RESULTS

### PSEN1 marmosets recapitulate the clinical trajectory of PSEN1 mutation carriers

C410Y KI inheritance followed the expected 1:1 Mendelian ratio in the founder male (Y410/+1; % KI = 47%, Supplemental Table 1A) and offspring of paternal carriers (WT/KI; % KI = 50%). However, offspring of maternal carriers showed significantly elevated inheritance (% KI = 67%, p<.05, Supplemental Table 1B).

By 6 weeks of age, equivalent to a 1-year aged human, PSEN1 marmosets exhibited elevated plasma Aβ42 (F[1,39]=7.254, p<.05) and Aβ42:40 (F[1,39]=17.14, p<.001), with no difference in Aβ40 (F[1,39]=.128, p>.05). The Aβ42:40 ratio peaked at 18 months before declining significantly through 42 months (Fig. 2). Other multiplex ELISA biomarkers did not differ between genotypes during infancy or adolescence, although NfL and total tau showed modest age-related increases beginning at 4 years (Supplemental Fig. 1).

**Figure 2.**
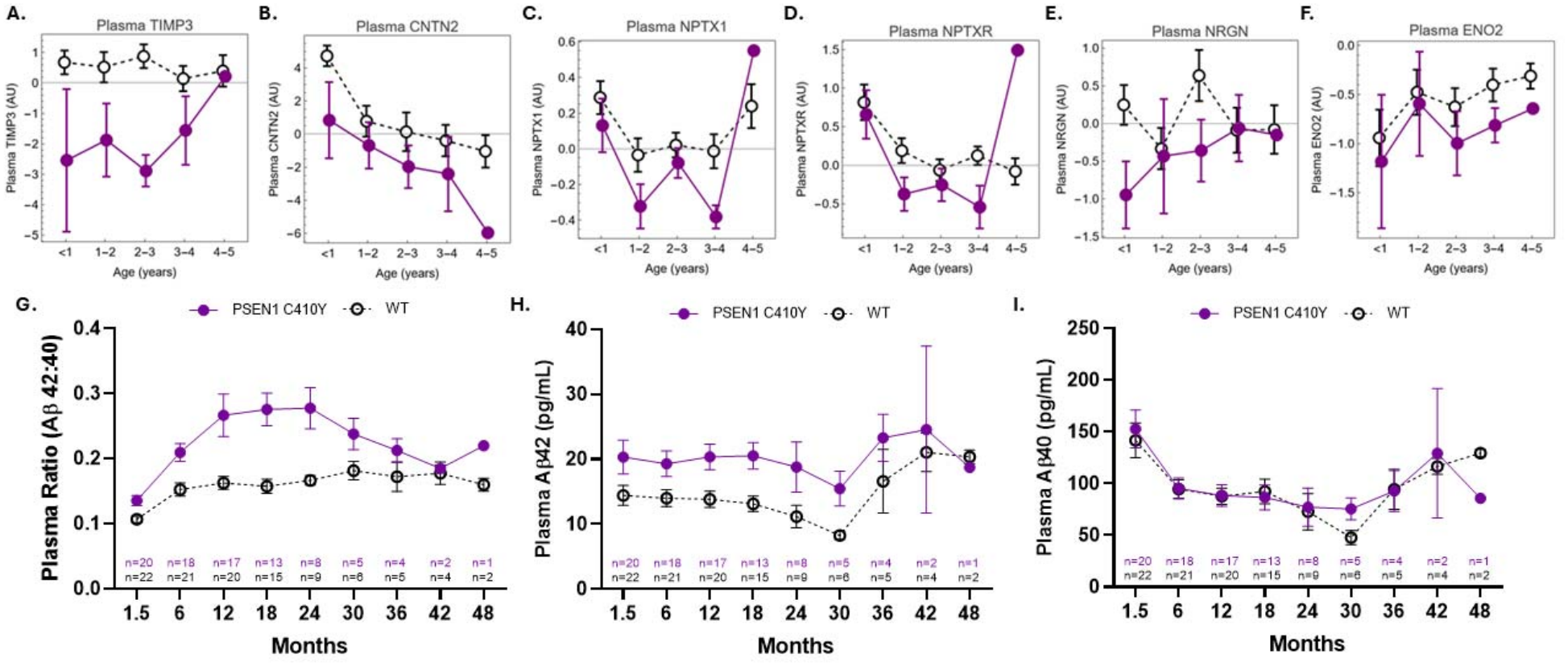
Longitudinal plasma amyloid-beta trajectory of PSEN1 C410Y mutation carriers (purple) and WT controls (black). A-F) NULISA CNS panel; A) TIMP3, B) CNTN2, C) NPTX1, D) NPTXR, E) NRGN, F) ENO2. G-I) MSD Aβ 4G8 plasma panel. Aβ40 (I) and Aβ42 (H) are depicted in pg/ml; Aβ42:40 (G) is depicted as a ratio. PSEN1 animals exhibit significantly elevated plasma Aβ42 and an Aβ42:40 ratio over WT animals from 1.5 months of age. The Aβ42:40 ratio appears to peak at approximately 18 months then decline to WT levels by approximately 42 months. No differences in Aβ40 between genotypes were found.

Plasma Aβ42:40 was not correlated with whole-brain PiB SUVR_cb_ (rho = −0.10, p > 0.05; n = 72 sessions from 44 animals), with no effect of genotype (p > 0.05; Fig. 3B). PiB SUVR_cb_ demonstrated genotype × age interaction in the thalamus, rising with age in PSEN1 (+1.21 × 10^⁻³^ SUVR/month) but not WT animals (−0.09 × 10^⁻³^; p < 0.05; Fig. 3C), and occipital cortex, where uptake declined with age in WT but not PSEN1 animals (p < 0.05). Other regions showed no significant interactions (p > 0.05; Supplemental Figs. 7–8). PiB difference maps revealed larger differences at ≥4 years (Fig. 3A). FDG SUVR_cb_ did not show a significant genotype×age interaction in any region (p > 0.05; Supplemental Figs. 9–10). MRI revealed a greater age-related parietal volume decrease in PSEN1 than WT animals (p < 0.05; Fig. 3D) with no differences in other regions (Supplemental Figs. 11–12). Myelin map signal increased with age in both genotypes and was lower in PSEN1 C410Y animals than WT in 10 of 13 regions, including whole brain (difference = −0.008 a.u., q = 0.02), grey matter, thalamus, and basal ganglia, with no significant age×group interaction in any region (Fig. 3E; Supplemental Fig. 12).

**Fig. 3.**
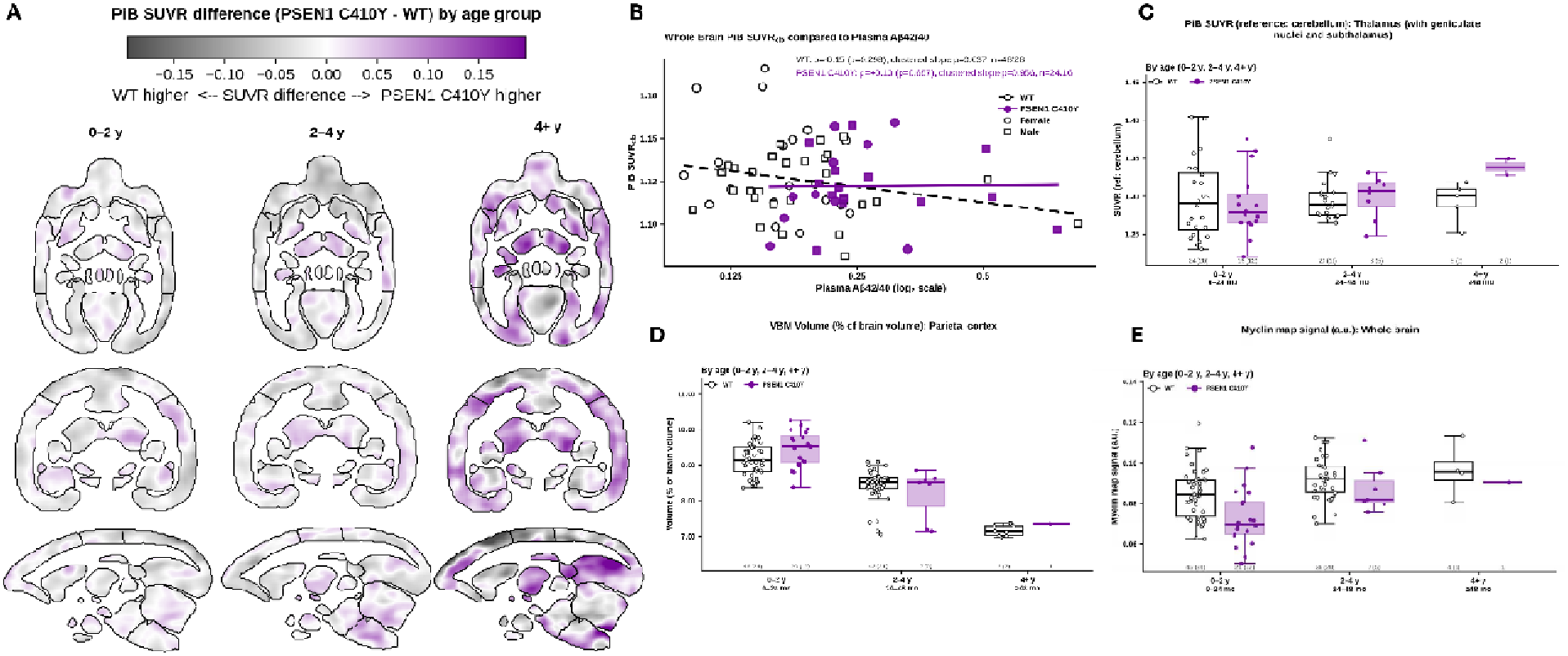
Neuroimaging results of PSEN1 C410Y mutation carriers (purple) and WT controls (white/black). A) PiB SUVRcb Difference Maps. Purple indicates higher and grey lower SUVRcb than the WT mean (scale −0.20 to +0.20). Maps are descriptive, from single animals, and no voxelwise statistics were applied. B)PiB SUVR_cb_ difference maps (PSEN1 C410Y - WT) depicted in age groups of 0-2 yr, 2-4 yr, and 4+ yr. Purple indicates higher PiB SUVR_cb_ in PSEN1 animals; gray indicates higher PiB SUVR_cb_ in WT animals. C) Whole brain PiB SUVR_cb_ plotted against plasma AB42:40 (log scale), with line indicating the linear fit. D) Thalamus (with geniculate nuclei and subthalamus) PiB SUVRcb by age group.. E) Parietal cortex volume (% of brain volume) by age group. F) Whole brain myelin map signal (T1w/T2w ratio, a.u.) by age group (0-2 yr, 2-4 yr, 4+ yr). Boxplots (C, E, F) are shown for visualization only; statistical analyses were based on linear fits across age (see Supplemental Fig. 8,10, & 12). Thalamic PiB SUVR_cb_ showed no significant change with age in WT animals (rho = −0.12, p>0.05) but increased with age in PSEN1 C410Y animals (rho = 0.44, p<0.05). Parietal cortex volume declined with age in both WT (rho = −0.89, p<0.05) and PSEN1 C410Y animals (rho = −0.89, p<0.05). Whole brain myelin map signal increased with age in both WT (+0.0003/mo, p = 0.004) and PSEN1 C410Y animals (+0.0007/mo, p = 0.003) and was lower in PSEN1 C410Y animals overall (group difference q = 0.02), with no significant age × group interaction (p = 0.155).

**Figure 4.**
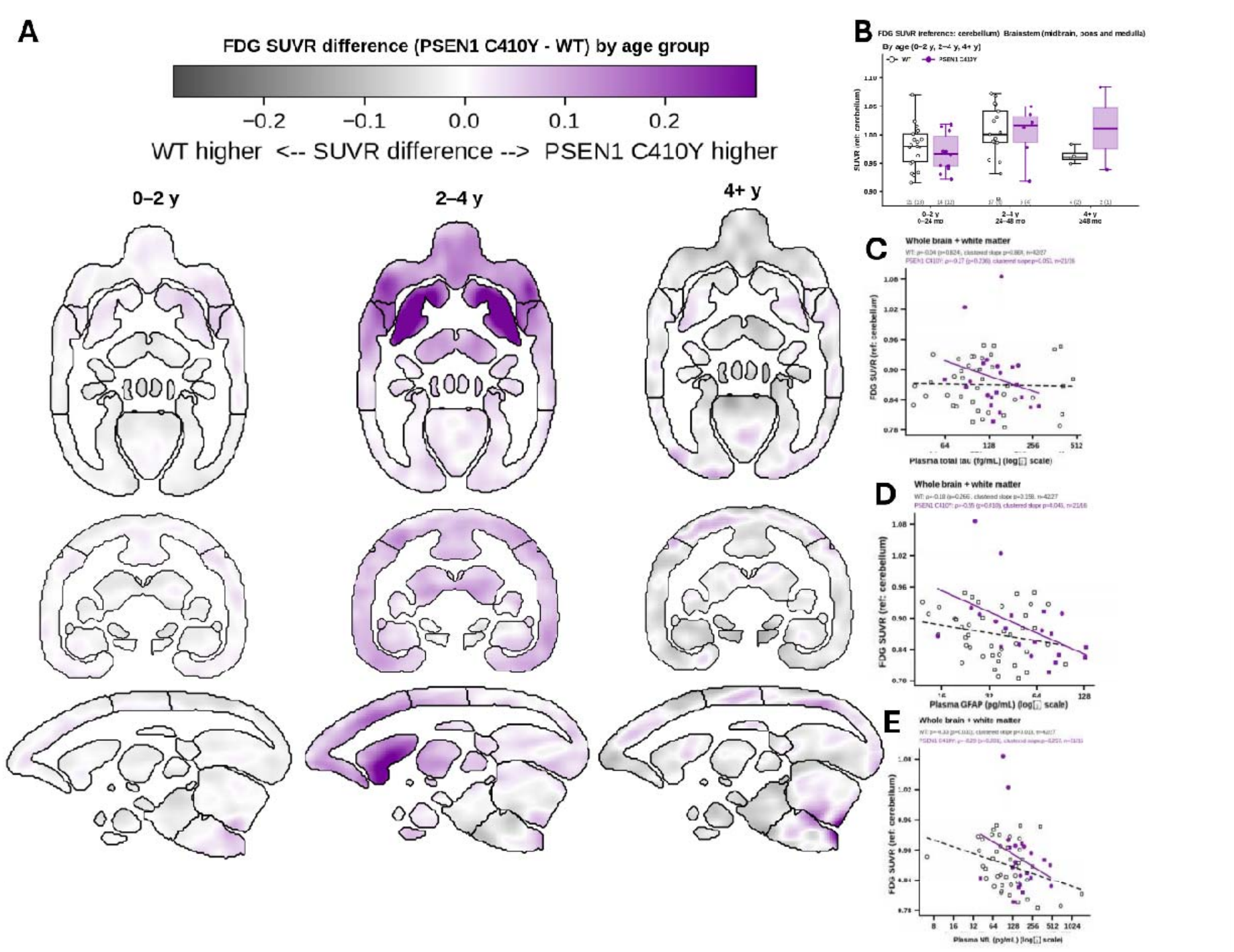
A) FDG SUVR_cb_ difference maps (PSEN1 C410Y - WT) depicted in the same age groups. E) Brainstem (midbrain, pons, and medulla) FDG SUVR_cb_ by age group. Brainstem FDG SUVRcb showed no significant change with age in WT animals (rho = 0, p>0.05) but increased with age in PSEN1 C410Y animals (rho = 0.37, p<0.05). C-E) Whole brain FDG SUVRcb compared to Log of plasma for total tau, GFAP, and NfL, respectively.

### Cognitive behavior was preserved throughout increasing amyloid accumulation

PSEN1 (n=7) and WT (n=24) animals showed comparable ETC during DMTP and DNMTP learning (F[1,29)=.827, p>.05), with greater errors to pass DNMTP criteria than DMTP (F[1,29]=24.71, p<.001) and no effect of genotype (Fig. 5A-B). Spatial working memory thresholds were also comparable at baseline (F[1,28)=2.080, p>.05) and longitudinal retesting (F[1,9]=2.443, p>.05; Fig. 5C).

**Figure 5.**
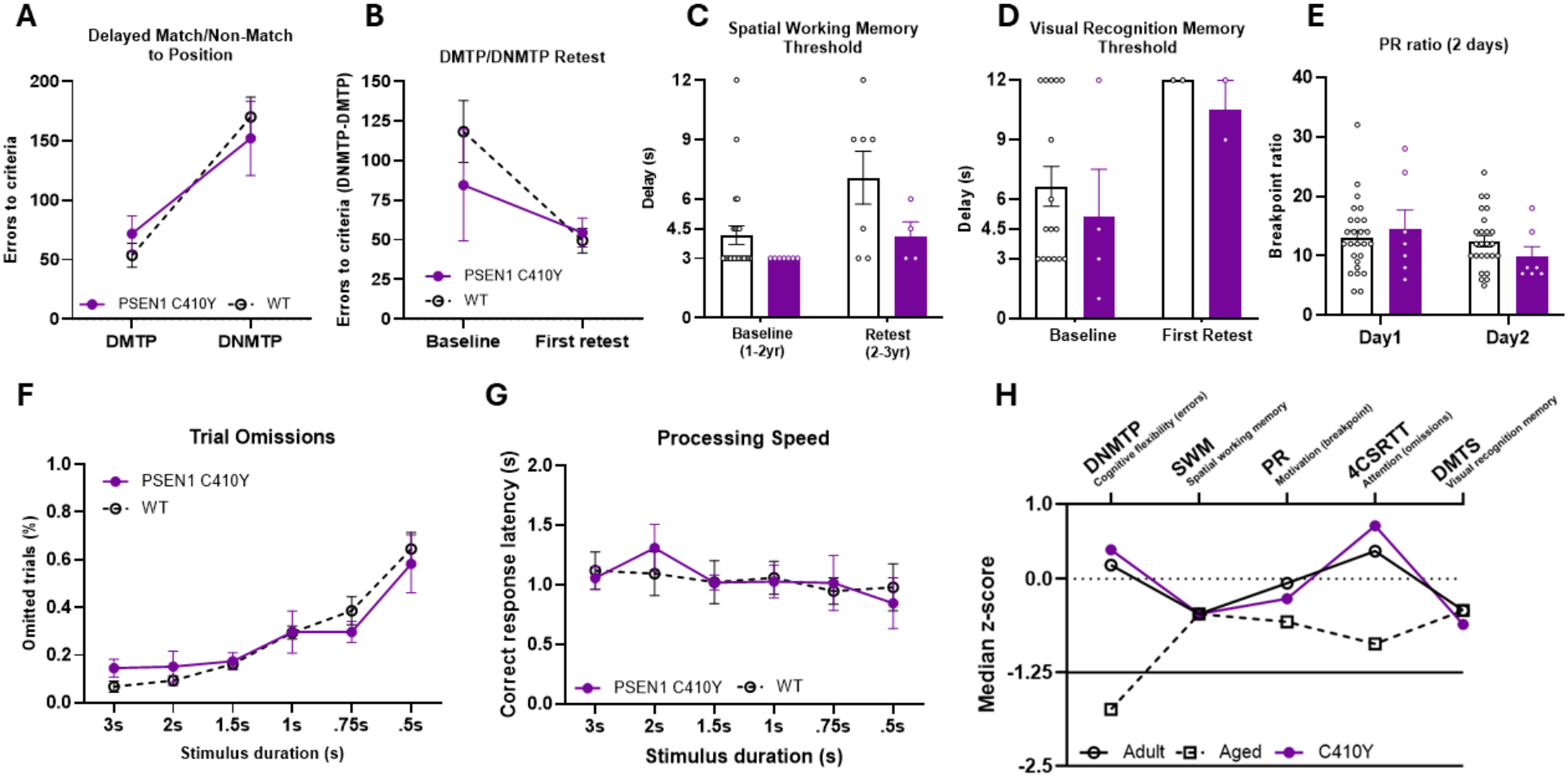
PSEN1 (purple) versus wild-type controls (black) on CANTAB cognitive performance. A) Errors to criteria on DMTP and DNMTP at baseline testing (1-2y). B) Errors to criteria difference score (DNMTP – DMTP) performance at baseline test (1-2y) and first longitudinal retest (2-3y), revealing initial group variability reduces with repeated testing. C) Spatial working memory threshold at baseline (1-2y) and first longitudinal retest (2-3y) on DNMTP task. D) Visual recognition working memory threshold at baseline (1-2y) and first longitudinal retest (2-3y) on DMTS task. E) Progressive ratio performance at baseline testing (1-2y) across two subsequent days of testing. F-G) Trial omission percentage (F) and correct response latency (G) at each stimulus duration in the baseline (1-2y) 4CSRTT task, averaged across two consecutive days of testing. H) Median Z-scores of PSEN1, adult WT, and aged WT animals on performance in each cognitive test.

Motivation, measured by PR breakpoint, did not differ between genotypes (F[1,31]=.044, p>.05; Fig. 5D).

In the 4CSRTT, all animals demonstrated stimulus-duration-dependent reductions in accuracy (F[5,105)=25.84, p<.0001; Supplemental Fig. 4A) and increase in omissions (F(5,100)=20.22, p<.0001; Fig. 5F), without genotype interactions (p>.05). Processing speed was likewise comparable between genotypes (F[1,7]=.001, p>.05; Fig. 5G).

Visual recognition memory thresholds did not differ between groups (F[1,20]=.4423, p>.05), while both demonstrated longitudinal improvements (F[1,20]=5.531, p<.05; Fig. 5E) consistent with preserved recognition memory.

### Synaptic signatures of PSEN1 marmosets differentiate from non-carriers from infancy into adulthood

Of 57 quantified proteins, 12 were significantly altered in PSEN1 animals (p < 0.05). CNTN2, TIMP3, Aβ38, CD40LG, BACE1, PGF, and FLT1 had reduced plasma abundances while PARK7, PDGFRB, VSNL1, BD-pTau231, and BD-pTau181had increased levels (BD denotes brain derived) (Supplemental Table 5). pTau217 levels also increased but not below significance (β = 0.30, p = 0.055). CNTN2 and TIMP3 are involved in synaptic and extracellular matrix development, and multiple additional synaptic development markers were decreased in *PSEN1* carriers but not individually significant: NPTX1 (β = −0.20, p = 0.055), NPTXR (β = −0.28, p = 0.23), NRGN (β = −0.49, p = 0.11), and ENO2 (β = −0.30, p = 0.19) (Figure 2).

### Lecanemab treatment was associated with amyloid-related imaging abnormalities (ARIA) that resolved with treatment cessation

Treatment subjects were selected based on sustained plasma amyloid elevations (Supplemental Fig. 5A-C), Aβ40 (Supplemental Fig. 5B), and Aβ42:40 (Fig. 6C) and baseline PiB PET findings showing elevated SUVRcb relative to WT averages in the parietal cortex and brainstem, with comparable whole-brain uptake (Fig. 6A; Supplemental Fig. 15). LEC peak plasma concentrations ranged from 270-349 ug/mL, consistent with clinical exposure levels for target engagement [23]. The calculated half-life (T1/2) was 4.75 days, supporting weekly subcutaneous dosing (Supplemental Table 8).

**Figure 6.**
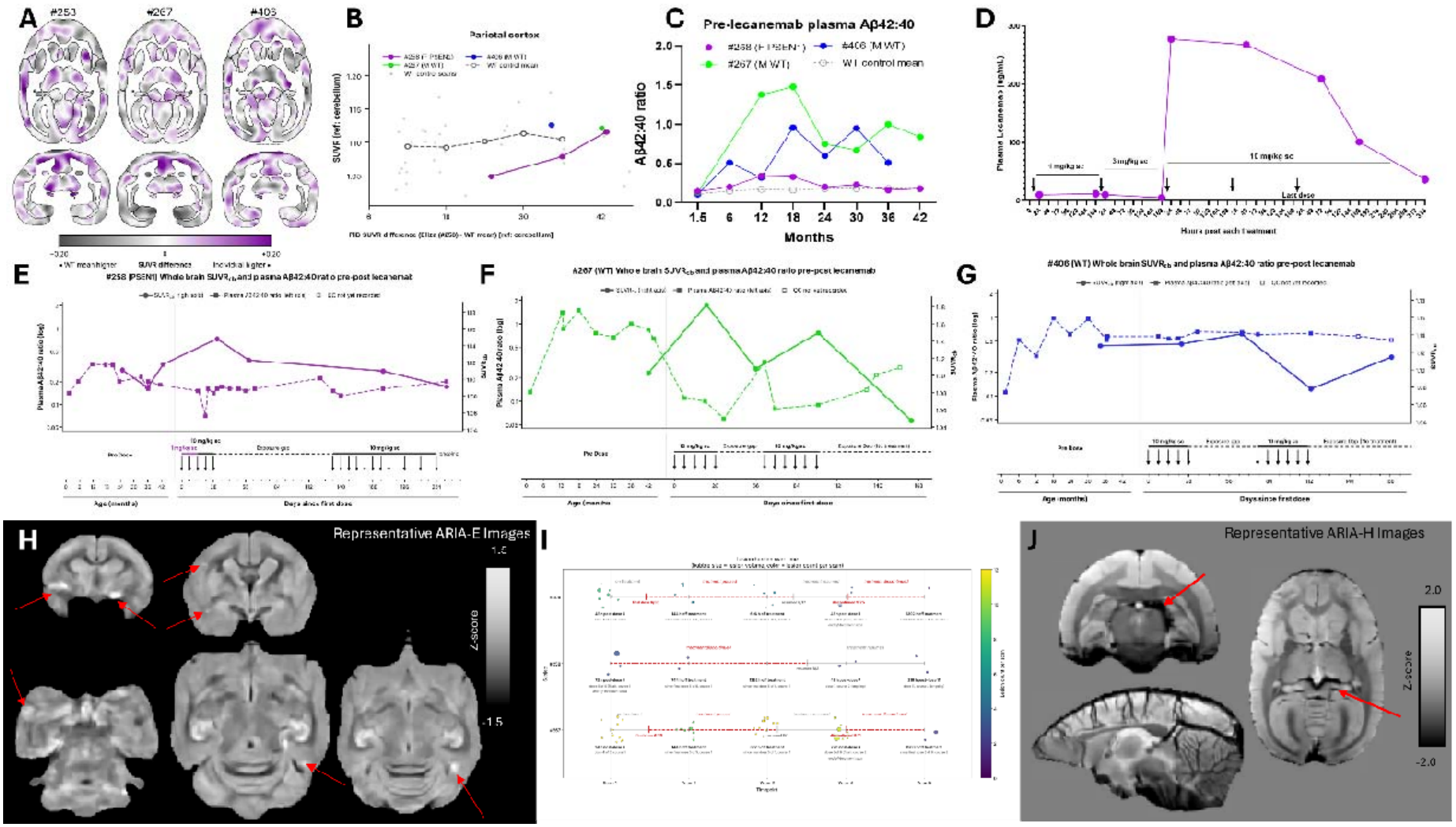
Lecanemab Pilot Study. A) PiB whole brain SUVR_cb_ in animals enrolled in lecanemab trials pre-treatment compared to WT controls. B) Plasma AB42/40 in animals enrolled in lecanemab trials pre-treatment compared to WT controls. C) PK/PD plasma analysis in 24-increments following weekly dosing to determine maximum concentration (Cmax), time to maximum concentration (Tmax), and half-life (T1/2). D) PiB hippocampus SUVR_cb_ pre- and post-treatment. E) F) G) H) Representative images of ARIA-E observed in subjects during lecanemab treatment, I) Representative images of ARIA-H observed in subjects during lecanemab treatment J) Quantification of number of hyperintensities and volume of hyperintensities over time (mm^3^)

All three animals developed hyperintensities consistent with ARIA-E after the fifth dose, with lesion number and volume tracking dosing history (Fig. 6H-J; Supplemental Table 3). Lesions resolved following treatment cessation, becoming absent or nearly absent by ∼8-9 weeks (1,392-1,560 hours): #258 had no residual lesions, while #406 and #267 had only 1 (0.7 mm³) and 2 (2.6 mm³) at ∼8 and ∼9 weeks, respectively. Susceptibility-weighted imaging revealed no characteristic gray-matter microhemorrhages associated with human ARIA-H. Only one scan vin #267 showed abnormal ventricular enlargement at 72 hours after the sixth and final dose (Fig. 6J and Supplemental Fig. 19B); this resolved after treatment cessation and was no longer present at the next scan (∼9 weeks later).

Plasma Aβ42:40 remained unchanged before treatment cessation in Subjects #258 and #406, whereas #267 exhibited a 90.6% reduction from baseline at 5 weeks, driven by decreased Aβ40 and Aβ42 following one 10 mg/kg dose. All three animals showed below-baseline PiB SUVR_cb_ between 163 and 233 days after initial dosing (Supplemental Figs. 16–17). Voxelwise difference maps (Fig. 17A–C) showed early post-dose increases in #258 and #267, most pronounced in #267 on day 22 (lateral and dorsal cortex, subcortical regions), and were weaker or absent 4–5 weeks after the last dose of the first period. On day 233 in #258 (after 16 doses) the map was close to zero with some regions decreased compared to baseline, and on day ∼165 days in #267 and #406 (after 11 doses each) the maps were mixed, with decreases over parts of the cortex.

Following the first treatment period, dosing was paused while ARIA-E lesions were monitored by MRI. Plasma Aβ42:40 remained stable in #258 and #406, but increased 433.3% in #267 over five weeks, driven by elevated Aβ42. Treatment resumed when lesion number and size decreased or stabilized relative to the preceding scan. During the second treatment period, #258 showed increases in Aβ42:40 (53.8%) and Aβ42 (56.6%) at 15 weeks relative to re-baseline. Subject #267 again exhibited reductions in Aβ42:40 (75%) and Aβ42 (84.4%) following a single dose, while #406 showed no plasma Aβ changes. Across all treatment periods, there was no change in motivation (PR, Supplemental Fig. 14A-C), attention (4CSRTT, Supplemental Fig. 14D-F), or activity (Supplemental Fig. 21A-C).

## DISCUSSION

These studies demonstrate the importance of the PSEN1 marmoset model for capturing early divergence in Alzheimer’s disease (AD) trajectories between mutation carriers and non-carriers, well before adulthood. PSEN1 C410Y marmosets were studied from birth, at a resolution not possible in human carriers [24]. Although carriers were indistinguishable on developmental milestones from yoked controls through 12 weeks, plasma Aβ42:40 was elevated by 6 weeks (approximately equivalent to a 1-year-old human). This ratio continued rising through adolescence and into early adulthood, peaking at 2-3 years (approximately 17–23 human years), consistent with reports of elevated amyloid during human adolescence and early adulthood [12]. Thereafter plasma Aβ42:40 declined, paralleling human trajectories and coinciding with the period when amyloid plaques become detectable by PET [25–27]. Synaptic protein expression was also reduced in carriers. In non-carriers, synaptic proteins (NPTXR, NPTX1, NPTX2, NRGN, and CNTN2) followed expected primate developmental synaptogenesis trajectories, increasing from infancy, plateauing through adolescence, and declining into adulthood [31–36]. Strikingly, PSEN1 carriers exhibited reductions in these proteins throughout the same developmental period into adulthood.

Consistent with plasma findings, thalamic PiB SUVR increased with age in PSEN1 carriers but not WT animals (∼1.1% per year, approximately 8 human years). This is significant as the thalamus and striatum are early amyloid sites in human autosomal dominant AD, including C410Y kindreds [8, 28]. PiB differences were greatest at ≥4 years (approx. 35–45 human years), where biomarker trajectories are expected to diverge [24]. FDG difference maps also showed higher striatal and frontal signal in PSEN1 animals at 2–4 years. Additionally, the T1w/T2w ratio, a semi-quantitative proxy for myelin content [29], was lower in young PSEN1 C410Y animals but increased with age in both genotypes, suggesting early myelin maturation differences consistent with white matter changes in human PSEN1 carriers [30].

Despite elevated early-life plasma Aβ, thalamic amyloid retention in adulthood, and modest reductions in synaptic proteins, carriers showed no measurable cognitive differences from non-carriers. The CANTAB-based cognitive assays used in these studies are analogous to clinical assessments sensitive to detect mild cognitive impairment in domains of spatial working memory and cognitive flexibility (DMTP/DNMTP), visual recognition memory (TU-DMTS), attention and processing speed (4CSRTT), and motivation (PR). These findings recapitulate clinical reports of amyloid deposition without cognitive impairment in PSEN1 C410Y carriers [7] and support the synaptic vulnerability hypothesis as an explanation for the disassociation between amyloid accumulation and cognition. Loss of synaptic plasticity, impaired synaptic integrity, and neuronal death are recognized as early signatures of AD [37], although cortical synaptic connectivity also declines during normal aging, contributing to age-related cognitive impairment [38]. While Aβ and tau are considered major contributors to AD-related synaptic dysfunction [37], we propose that early signatures of synaptic vulnerability in mutation carriers increase susceptibility to age-related pathology. Across PSEN1 mutations, the age of frank pathology typically emerges between 30-50 years [39]; in C410Y, onset is reported at 48-50 years [40–41], equivalent to a 6-year-old marmoset. This makes the marmoset uniquely positioned to identify early-life, primate-specific molecular and cellular mechanisms in PSEN1 carriers and inform more effective early interventions. Together, these findings highlight the importance of studying the critical period of early-life vulnerability as a contributor to later-life cognitive dysfunction.

Translational relevance is further supported by the initial LEC studies. Although we recognize that the three subjects reported here reflect a pilot study, all animals (one carrier and two non-carriers) exhibited non-symptomatic ARIA, offering the first predictive model of ARIA occurrence and reversibility. Early observations also indicated a subject- and time-dependent relationship between plasma Aβ and PET/PiB signals following LEC treatment. The marmoset lifespan bridges critical gaps in preclinical therapeutic testing: murine studies suffer from short lifespan and the necessary murinization of antibodies, while *in vivo* macaque studies to date have not reported amyloid plaques or ARIA [42]. Thus, the marmoset provides a powerful platform for evaluating candidate AD therapeutics and risk factors not capable of recapitulation in other models.

While age is indeed the greatest risk factor of Aβ and tau protein deposition, loss of synaptic density, cognitive decline, and AD diagnosis, there is substantial genetic variability in LOAD as well as EOAD progression and presentation. This genetic variability, including causative EOAD mutations such as PSEN1, may accelerate other physiological processes, including loss of synaptic protections that can be revealed in lifespan marmoset studies. We have reported here the multimodal characterization of PSEN1 C410Y marmosets up to 4 years of age alongside LEC intervention reveals early amyloid and synaptic abnormalities in the context of intact cognition. These findings underscore the necessity of interrogating how genetic risk interacts with amyloid dynamic and the aging process, and they provide further evidence for why amyloid in isolation does not have a causal relationship with cognition.

## Acknowledgements

The authors are grateful to our dedicated marmoset veterinary and husbandry colleagues who provide exceptional care of the marmosets and assistance with these studies. Data and analysis are available via the AD Knowledge Portal (https://adknowledgeportal.synapse.org/). The AD Knowledge Portal is a platform for accessing data, analyses, and tools generated by the Accelerating Medicines Partnership (AMP-AD) Target Discovery Program and other National Institute on Aging (NIA)-supported programs to enable open-science practices and accelerate translational learning. The data, analyses and tools are shared early in the research cycle without a publication embargo on secondary use. Data is available for general research use according to the following requirements for data access and data attribution (https://adknowledgeportal.synapse.org/Data%20Access). To access data resources described in this manuscript, see https://doi.org/10.7303/syn78798943.

## Sources of Funding

This work was supported by: Cardiovascular Imaging Fellowship T32HL129964-10, U19AG074866, National Institute on Aging, SAP 4100083102, Pennsylvania Department of Health. This work used the University of Pittsburgh’s HTC cluster, supported by NIH award S10OD028483.

## Disclosures

Stacey J. Sukoff Rizzo has served as a consultant for Hager Biosciences and GenPrex, Inc. and holds shares in Momentum Biosciences. Gregory W. Carter has served as a consultant for Astex Pharmaceuticals. Nicholas T Seyfried has served as a consultant and received royalties or licenses for Emtherapro and has a leadership or fiduciary role in Emtherapro and Arc Proteomics. Lauren Bailey, Laurel Dieckhaus, Vinicius P. Campos, Takeshi Murai, Diego Szczupak, Lauren Mongeau, Leila Letica, Ryan Dyer, Abbey Setlik, Duc Duong, David Schaeffer, Lauren K Hayrynen Schaeffer, Tingting Zhang, Annat Haber, Catrina Spruce, Seung-Kwon Ha, Gregg E Homanics, and Afonso C Silva have no disclosures to report.

## Notes

https://adknowledgeportal.synapse.org

