## Supplemental Material for "Recapitulation of the Alzheimer’s disease trajectory in marmosets with PSEN1 mutations reveals preserved cognitive function in the presence of early amyloid-beta accumulation"

**Supplemental Methods**

Subjects

Subjects were housed in an Association for Assessment and Accreditation of Laboratory Animal Care International (AAALAC)-accredited facility at the University of Pittsburgh and maintained at a temperature range of 76 to 78°F and 30% to 70% humidity, with a 12 h:12 h light/dark cycle (lights on at 7 a.m.). Subjects were fed a diet consisting of twice daily provision of commercial chow (Callitrichid High Fiber Diet #5LK7, Lab Diet; Marmoset Diet TD#130059, Envigo Teklad, Madison, WI, USA), supplemented with fresh fruit and vegetables daily with drinking water provided ad libitum. Foraging materials and enrichment were also provided daily. All experiments were planned as life span studies unless welfare concerns deemed humane euthanasia necessary under the direction of a veterinarian.

Spatial Navigation

Valley egocentric spatial navigation and fine motor test was conducted using an in-house fabricated Valley panel (see Marshall et al., 2001). Prior to testing, animals underwent a preference test for preferred reward (dehydrated marshmallows or proportionally cut mini yogurt drops or cake). To quantify egocentric spatial navigation, the animal’s limb contacting the plexiglass during an attempted arm entry was recorded as a hit. This score was divided by the total number of reach attempts the subject made through the slot, such that a score of 0% indicated an animal missed the opening every time they attempted an arm entry, and a 100% indicated an animal never failed to miss the opening with each attempt. In fine motor quantification, dropping the reward after a successful retrieval subtracted 1 point from the animal’s score for each drop. Knocking the reward from its original step resulted in no points awarded for that step, even if the animal successfully retrieved the reward afterwards.

Spatial navigation was analyzed as accuracy to successfully navigate a forelimb through the entry of the valley panel to retrieve a reward. As a secondary measure of fine motor ability, successful retrieval of each reward without dropping or knocking it from each step was positively scored depending on the step distance (1 for the lowest step, 5 for the highest step, etc) with a maximal score of 30.

Delayed matching and non-matching to position

Delayed matching to position (DMTP) and delayed non-matching to position (DNMTP) are designed to probe a subject’s spatial learning, working memory, and cognitive flexibility in reversal. Both tasks consisted of two phases: a sample phase, in which the subject was presented with a single stimulus on the left or right side of the screen, and a choice phase, in which the subject was presented with two stimuli, one on the left and one on the right side of the screen. During the DMTP sample phase subjects were required to touch the sample which appeared on left or right side of the screen followed by the choice phase presented after a 1sec delay period. Choice phase responses to the same location as the sample phase (left or right) were rewarded, while responses to the opposite location resulted in a 5s white screen timeout and no reward. Advancement criteria for each task was = ≥80% accuracy for two consecutive days.

Once criteria were met, subjects advanced to DNMTP in which sample and choice phases are identical to DMTP, though the rule is reversed, and subjects were rewarded for pressing the opposite location to the sample following a 1 sec delay period. Once subjects achieved ≥80% accuracy for two consecutive days, they were advanced to delay sessions which increased at delays of (3s, 4.5s, 6s, 9s, 12s), or until the subject’s accuracy was reduced by 20% from their baseline, which determined their delay threshold at baseline which served as a reference to relate changes with longitudinal testing.

DMTP and DNMTP were further divided into learning stages for each individual animal: perseveration (below chance accuracy), chance (chance level accuracy), and improvement (above chance accuracy).

Neuroimaging

PET/CT acquisition

[¹⁸F]-FDG was produced by SOFIE (Morgantown, WV) and [¹¹C]-PiB by the PET Radiochemistry Laboratory at the University of Pittsburgh. Animals were fasted (NPO) before scanning, with fasting onset staggered relative to each animal’s scan time to standardise fasting duration. Fasting duration affects blood glucose and in turn FDG uptake, therefore blood glucose was measured on a venous blood draw immediately before each injection: before PiB (about 3 to 4 hours fasted) and before FDG (about 4.5 to 5.5 hours fasted). PiB preceded FDG within a visit. Animals received a lateral tail-vein catheter where possible, otherwise a saphenous catheter. The target dose was 18.5 MBq (range 15 to 24 MBq; 0.5 mCi) for both tracers, followed by a saline flush. This is the ADNI2 FDG dose (185 MBq) scaled down tenfold for the marmoset’s body weight, and it lies below the count-rate level at which the Bruker Si-78 performs optimally. The same dose was used for PiB because the marmoset’s rapid circulation (about 250 bpm under anaesthesia) distributes the tracer quickly in a small blood volume. Animals were anaesthetised with 2.5% isoflurane via nose cone, with depth confirmed by reflex testing, and positioned in the sphinx position with a head fixation system and ear bars. Oxygen saturation and heart rate (AccuWave Portable) and respiratory rate and temperature (SA Instruments Model 1030) were monitored throughout. PiB was acquired for ~90 minutes and FDG for ~60 minutes. SUV was averaged over 20–35 minutes (PiB) and 30–40 minutes (FDG). A CT scan accompanied each PET acquisition. CT parameters: FOV 79.6 × 81.1 mm, 200 μm resolution, 1 mm Al filter, 797 μA, 60 kV, [smoothing width], 30% beam-hardening correction, single-ring artifact correction, Hounsfield-unit calibration, automatic alignment correction, automatic mapping, Hamming back-projection filter. Animals were recovered and housed overnight to allow radioligand decay.

MRI acquisition

Animals were anaesthetized with 2% isoflurane, with heart rate, SpO₂, respiratory rate and temperature recorded. MRI was performed at the University of Pittsburgh on a 9.4 T/30 cm magnet (Bruker) with a 20 cm, 300 mT/m gradient set (Resonance Research Inc.), a 16-rung high-pass birdcage transmit coil and a home-built 16-channel phased-array receive coil. T1-weighted MPRAGE: TR 6000 ms, TE 3.3 ms, inversion delay 1400 ms, flip angle 12°, 1 average, acceleration factor 2 (phase-encoding), FOV 42 × 35 × 25 mm, matrix 168 × 140 × 100, 250 μm isotropic, 11 min. T2-weighted 2D-RARE: TR 30 s, TE 46 ms, RARE factor 7, acceleration 2, same FOV, matrix and resolution, 5.5 min. SWI (3D multi-echo gradient echo): TR 60 ms, first TE 6 ms, echo spacing 5 ms, 6 echoes, flip angle 14.7°, acceleration 2, same FOV, matrix and resolution, 7.5 min; earlier acquisitions used a single-echo version (TE 26 ms) with the other parameters unchanged. FISP (3D, no inversion pulse; CSF hypointense): TR 3.7 ms, TE 1.85 ms, flip angle 15°, 1 average, acceleration factor 2 (phase-encoding), FOV 42 × 35 × 23 mm, matrix 168 × 140 × 92, 250 μm isotropic, 44 s.

Image processing

T1-weighted scans were reoriented, denoised with BM4D [1], bias-field corrected with N4[2] and brain-extracted in DSI Studio [3,4], then registered to the Marmoset Brain Mapping template [5,6] with ANTs using rigid, affine and SyN stages [7,8]. The MBM atlas was inverse warped into each subject's native space to define regions of interest (more details in ROI construction for PET and MRI) and used to approximate individual subject’s tissue volume [9]. PET images were denoised with BM4D, reoriented, rigidly registered to the animal’s CT and carried into template space through the CT-to-template transform. For animals that later entered a treatment study (see Lecanemab Pilot Study section), only pre-treatment scans were analyzed.

Multimodal registration and derived contrasts

Each additional scan was first rigidly registered to the same animal’s T1, which corrects small movements between sequences within a session. The aligned image was then carried into template space with the animal’s existing T1-to-template transform (antsApplyTransforms), without a new registration for each modality. T1w/T2w ratio, a proxy for myelin content [10]. Susceptibility-weighted images were computed from the unwrapped phase and magnitude images (ROMEO), and multiplying the unwrapped phase by the magnitude image [11].

Reference region Selection for PET SUV

A reference region should be one that is unaffected by the factor under study, because any change in the reference carries into the ratio [16]. Most amyloid PET studies have used the cerebellum as the reference [12,15], cerebral white matter has been proposed for longitudinal amyloid PET [14,15], and for FDG the pons was proposed because pontine glucose metabolism is preserved in Alzheimer’s disease [13], while FDG ageing studies have also used the whole brain and the cerebellum, without consensus [16]. Since age is the main variable in our cohort (about 9–64 months [update: PiB scans now span 9–78 months]), we tested whether raw SUV in four candidate regions (cerebellum, pons, white matter, whole brain) changed with age, using Spearman’s correlation and a linear regression with standard errors clustered by animal (Supplementary Fig. 5 and Supplementary Table 3). For PiB, none of the candidates changed with age (ρ = +0.14 to +0.17, p = 0.16–0.25; slopes +2.8 to +3.3% per year, all 95% CIs including zero). For FDG, SUV declined with age in all four candidates at similar rates (−5.4 to −5.8% per year; FDR q = 0.006). The Spearman correlation was significant for the whole brain (ρ = −0.27, p = 0.030) and white matter (ρ = −0.26, p = 0.041) but not for the cerebellum (ρ = −0.23, p = 0.069) or pons (ρ = −0.23, p = 0.070). We therefore used the cerebellum as the reference region for both tracers (SUVR = ROI SUV ÷ cerebellar SUV).

ROI construction for PET and MRI

Regions were created with the MBM v3.0.1 atlases (106 cortical areas, 20 subcortical structures). Each ROI was the sum (volumes) or the voxel-weighted mean (SUV, myelin values) of its member atlas regions, with left and right labels combined. The four global ROIs overlap: the whole brain contains all the others, and the midbrain nuclei belong to both subcortical grey matter and the brainstem. The whole-brain ROI comprised every cortical and subcortical atlas label (including the cerebellum), plus a white-matter, and the pons and medulla masks. Cortical grey matter comprised all 106 cortical areas, and subcortical grey matter comprised 18 of the 20 subcortical structures (all except the cerebellum and the septum). The brainstem comprised the midbrain nuclei (superior and inferior colliculi, periaqueductal grey and substantia nigra), the pons and the medulla, excluding cerebellar and cortical voxels. The five cortical ROIs were the frontal (28 areas), temporal (29), parietal (26), occipital (17) and insular cortex (6). The thalamus ROI included the lateral and medial geniculate nuclei, the zona incerta and the subthalamus. The hypothalamus was a single atlas region, the amygdala–hippocampal formation comprised the amygdala and the hippocampal formation, and the basal ganglia comprised the caudate, putamen, accumbens and globus pallidus. The septum belonged to no ROI other than the whole brain, and the claustrum and habenular nuclei contributed only to subcortical grey matter.

Pons and medulla structures are not labelled in the atlas. Separate masks were manually drawn on the MBM T1weighted template by a neuroimager using the approach described in Oba’s paper for the pons (flush with the adjacent MBM atlas ROI for the midbrain) and Reetz’s paper for the medulla [17,18]. The manual segmentations were added to the atlas’s midbrain nuclei to form the brainstem ROI to the atlas labels to form the whole-brain ROI.

MRI measurement

The atlas label images, the white-matter segmentation and the pons/medulla masks were warped to each scan with the inverse affine followed by the inverse nonlinear warp (nearest neighbour), onto the scan’s own T1[7,8]. Volumes were voxel counts × voxel volume in native space. Brain volume was the volume of the binary brain mask in each animal’s native space (mm³). Myelin values were the mean of the z-scored T1w/T2w map within each ROI mask [10].

PET measurement

SUV images were warped to the template using their corresponding CTs [7,8]. The ROI value was the voxel-weighted mean SUV of the member regions. SUVR was the ROI mean divided by the mean SUV of the cerebellar label, the reference region, which was not tested as an ROI.

Statistical analysis for PET

FDG and PiB were analyzed separately. For each of the 13 ROIs, SUVR_cb_ was regressed on age (centered on the mean scan age: PiB 25.3 months, FDG 22.5 months), genotype (WT as reference), and their interaction by ordinary least squares. Since some animals were scanned more than once, standard errors were clustered by animal (t distribution, animals − 1 degrees of freedom), which accounts for the non-independence of repeated scans. Same-day scans of an animal were averaged. The age × genotype interaction was the primary test.

Statistical analysis for MRI volumes

Statistical analysis for MRI volumes

Each region’s volume was divided by that scan’s brain volume and multiplied by 100. Scans of an animal on the same day were averaged. Between-subject age was the animal’s mean age across its scans, and within-subject age was the deviation of each scan from that mean (months), which separates age differences between animals from change within an animal. For each ROI: volume (% of brain volume) ~ genotype + sex + age_between + age_within + genotype × age_between + genotype × age_within + (1 | animal), fitted by restricted maximum likelihood (REML). The primary contrast was genotype × within-subject age.

Lecanemab Pilot Study

Subjects and enrollment

Enrollment criteria were based on the clinical criteria of the Clarity AD study, which required amyloid positivity determined by PET and/or CSF measurement of Aβ, here assessed with plasma Aβ and ¹¹C-PiB. The subjects were a female PSEN1 mutation carrier (#258, aged 3.6 years at the first dose; not pregnant or nursing at enrollment), a male WT (#267, 3.6 years) and a male WT (#406, 3 years). All completed baseline assessments before their first doses.

Drug

Leqembi (lecanemab; LEC) was purchased from the University of Pittsburgh pharmacy and diluted in sterile saline. It was administered subcutaneously (SC), initially once per week.

Dose design and pharmacokinetics

A multi-ascending dose (MAD) design was used to find the dose achieving plasma exposures comparable to those of the clinical regimen, allometrically scaled. Blood was collected for pharmacokinetic analysis before each dose and throughout the week preceding the next dose, and plasma exposure guided the next ascending dose

ARIA-E and ARIA-H Assessment

To detect ARIA-E (vasogenic edema and sulcal effusion), fast imaging with steady-state precession (FISP) sequence was used, where cerebrospinal fluid (CSF) signal was hypointense, producing FLAIR-like contrast in which edema appears hyperintense. ARIA-H (microhemorrhages and superficial siderosis) was assessed using susceptibility-weighted imaging (SWI). Scans were reviewed by group of neuroimagers. ARIA-E was assessed by identifying the number and size of hyperintensities on the CSF-nulled images, and ARIA-H was assessed using difference maps generated from (SWI scans acquired at baseline and post-treatment timepoints). If ARIA was detected, treatment was paused until ARIA was resolved or stabilized.

**Supplemental Results**

Developmental assessments

Developmental milestones were analyzed at the first PNW there was qualitative presentation of the developmental assessment and at the PNW when passing criteria was met (developmental assessment was present two consecutive weeks). PSEN1 infants (n=19) and non-carrier WT infants (n=49) did not differ in the PNW at which they first achieved a developmental milestone (F[1,1161]=.093, p>.05) or ultimately passed the milestone (F[1,064]=.186, p>.05). Individual comparisons applying a Bonferroni correction confirmed no significant effect of genotype on any developmental assessment.

Spatial Navigation

There were no differences in egocentric spatial navigation accuracy in PSEN1 relative to WT beginning at 1 year of age and longitudinally (F[1,53]=.091, p>.05). Accuracy improved with longitudinal retest across both PSEN1 and WT consistent with practice effects (F[2,31]=4.228, p<.05), where performance improves across repeated exposure to the task, irrespective of genotype consistent with preserved task cognition (Supplemental Fig. 2).

Cognition

DMTP/DNMTP: PSEN1 animals did not differ from WT in number of errors per learning stage (F[3,27]=1.110, p>.05), with errors during the perseveration and chance stages increasing for both genotypes in DNMTP over DMTP (F[3,27]=11.242, p<.001; Supplemental Fig. 3).

4CSRTT: Rates of incorrect (Supplemental Fig. 4B) and premature responding (Supplemental Fig. 4C) were lower than rates of omissions and not significantly affected by genotype.

PET quantification

PiB and FDG SUVR were calculated with the cerebellum as the reference region. Regional values were extracted in template space for 13 regions: whole brain (atlas labels plus white matter, pons and medulla), grey matter, subcortical grey matter, brainstem, and the frontal, temporal, parietal, occipital and insular cortices, thalamus, hypothalamus, amygdala-hippocampal formation and basal ganglia. Same-day scans of an animal were averaged. Scans after the start of lecanemab treatment were excluded from these analyses.

Genotype × age models

SUVR was modelled as age, genotype and their interaction by ordinary least squares with standard errors clustered by animal (cluster-robust, t-distribution with animals − 1 degrees of freedom), so repeated scans of one animal did not count as independent. This gave an age slope for each genotype and the slope difference (age × genotype).

Plasma Aβ42/40 and PiB SUVR_cb_

Aβ42/40 was calculated as Aβ42 divided by Aβ40. Each plasma sample was matched to the PiB scan of the same animal (within 180 days). Associations with regional SUVR_cb_ were assessed by Spearman correlation within each genotype.

Genotype PET difference maps

For each age group (0–2, 2–4 and ≥4 years), the group mean SUVR map of the WT animals was subtracted from that of the PSEN1 animals, voxel by voxel, within the template brain mask, using every scan in the age group. The maps show effect sizes, not significance, and no voxel-wise statistics or correction were applied.

Regional volumes from T1-weighted MRI

Regional volumes were extracted for the same 13 regions in template space and expressed as a percentage of brain volume (the volume of the binary brain mask). Same-day scans were averaged. Genotype × age was tested with the clustered model described above.

**Supplemental Results**

Plasma Aβ42/40 and PiB SUVR

Each PiB session was matched to the animal’s nearest date-validated plasma draw within ±180 days (67 of 68 sessions matched; median gap 29 days), giving 67 sessions from 44 animals (WT 42/28, PSEN1 25/16). Across all animals, Spearman correlations were not significant in 11 of 13 regions (p > 0.05; rho −0.14 to +0.04 outside the two below). Aβ42:40 was inversely correlated with occipital SUVRcb (rho = −0.30, p < 0.05) and positively with brainstem SUVRcb (rho = +0.33, p < 0.05); the matching slopes with standard errors clustered by animal were also p < 0.05. The occipital correlation was present in WT animals (rho = −0.36, p < 0.05) but not in PSEN1 (rho = −0.12, p > 0.05), and it remained after adjusting for genotype (p < 0.05). The brainstem correlation was carried by PSEN1 animals (rho = +0.63, p < 0.05; WT rho = +0.15, p > 0.05) and was not significant after adjusting for genotype (p > 0.05). In PSEN1 animals the frontal cortex was also positively correlated (rho = +0.41, p < 0.05), and in WT animals the hypothalamic clustered slope was p < 0.05 (rho = −0.24, p > 0.05). All other regional correlations were p > 0.05.

Genotype × age in PiB SUVR_cb_

The model regressed SUVRcb on age (centred at 25.3 months), genotype and their interaction, with standard errors clustered by animal (68 sessions, 44 animals). The thalamic interaction was p < 0.05 (PSEN1 +1.17 × 10⁻³ SUVR/month, p < 0.05; WT −0.30 × 10⁻³, p > 0.05; slope difference 1.47 × 10⁻³). The occipital interaction was p < 0.05 (WT −0.92 × 10⁻³, p < 0.05; PSEN1 −0.10 × 10⁻³, p > 0.05; slope difference 0.83 × 10⁻³). All other regions had interaction p > 0.05. Within genotypes (secondary), age slopes were p < 0.05 in WT for the subcortical grey matter, temporal and occipital cortex, hypothalamus and limbic region (all negative), and in PSEN1 for the thalamus (+1.17 × 10⁻³), the parietal cortex (+0.58 × 10⁻³) and the limbic region (−1.14 × 10⁻³).

PiB genotype difference maps

The maps show PSEN1 minus WT group means (effect sizes). At 0–2 years (WT 22 scans/19 animals; PSEN1 16/12) the differences were small, with slightly higher PSEN1 in the frontal cortex. At 2–4 years (WT 17/10; PSEN1 8/5) they were again small, with modest PSEN1 elevations in subcortical grey matter and the brainstem. At ≥4 years they were larger, with higher PSEN1 in the occipital and temporal cortex, thalamus and brainstem, and higher WT in the dorsal frontal and parietal cortex.

Genotype × age in FDG SUVR_cb_

Only the brainstem showed a genotype × age interaction (p < 0.05; PSEN1 slope +1.2 × 10⁻³ SUVR/month, p < 0.05; WT slope ≈ 0, p > 0.05); the other 12 regions had interaction p > 0.05. The only other within-genotype slope with p < 0.05 was a positive WT slope in the limbic region (+1.0 × 10⁻³ SUVR/month; interaction p > 0.05).

FDG Genotype Difference Maps

The maps show PSEN1 minus WT group means (effect sizes), by age group (Fig. 4D). At 0–2 years, the differences between WT and PSEN1 were small. At 2–4 years, PSEN1 animals had higher striatal and frontal SUVRcb (6 scans from 4 animals; not significant). At ≥4 years, most regions did not have a large difference except for some higher signal in posterior parts of the brainstem.

Regional volumes

Regional volumes (% of brain volume) declined with age in both genotypes (p < 0.05) in grey matter, and in the frontal, parietal, occipital and insular cortex. In WT animals only (p < 0.05) the decline was present in subcortical grey matter, temporal cortex, basal ganglia, limbic region and thalamus. Neither genotype showed an age effect (p > 0.05) in the brainstem or hypothalamus, and whole-brain volume (mm³) did not change with age in either genotype. The parietal cortex was the only region with a genotype × age interaction (p < 0.05). The slope was more negative in PSEN1 (−0.060 % of brain volume/month) than in WT (−0.043 %/month; difference −0.017). All other regions had interaction p > 0.05.

Lecanemab Pilot Study

Pre-Treatment PiB SUVR_cb_

Pre-lecanemab PiB SUVR_cb_ of the three treated animals (#258, #267, #406 pre-dose sessions) was calculated from the average uptake over [20–35] minutes of the dynamic scan and compared descriptively with untreated WT controls (40 sessions from 26 animals; Supplemental Fig. 15). For each subject, the pre-treatment scan was the most recent PiB scan before the first dose and later scans were compared with it.

At their last pre-dose scan, all three animals were above the WT mean in the parietal cortex (+0.013 to +0.048 SUVR_cb_), two were above it in the brainstem (+0.010 and +0.012; #267 −0.005), and all were within ±0.02 of the WT mean for the whole brain. The two earlier scans of #258 (25 and 36 months) were below the WT mean in most regions.

Voxelwise maps of each treated animal's difference between pre-dose PiB SUVR_cb_ and the WT mean (Fig. 6A) showed small, spatially heterogeneous differences, with focal patches above the WT mean (up to about +0.20) next to regions at or below it. The pattern differed between animals, and the patches did not follow single anatomical regions. In all three animals, SUVR was higher along the dorsal midline cortex and in parts of the thalamus. This is consistent with the regional means being close to the WT mean while individual sub-regions appeared elevated, which averaging over whole regions obscures.

PiB SUVR across the treatment periods

Each animal’s baseline was its most recent pre-dose scan (#258, 2026-02-17; #267, 2026-04-10; #406, 2026-03-19). Changes are descriptive, from single animals, and timings are relative to the dosing record (Supplemental Table X1, whole brain; Supplemental Table X2, regions).

Each animal's baseline was its most recent pre-dose scan (#258, 2026-02-17; #267, 2026-04-10; #406, 2026-03-19). Changes are descriptive, from single animals, and timings are given in days after each animal's first dose and relative to the dosing record (Supplemental Table X1, whole brain; Supplemental Table X2, regions).

In #258, whole-brain SUVR rose modestly on day 31, 72 hours after the fifth and last dose of the first period (+0.030, +2.7%), and was near baseline on day 59, 744 hours (4.4 weeks) after that dose (+0.005, +0.4%). It was slightly below baseline on day 177, 48 hours after the seventh dose of the second period (dose 12 overall; −0.008, −0.7%), and lower on day 233 (−0.027, −2.4%). The day 233 scan followed 16 doses (142 mg/kg cumulative) and was taken 216 hours (9 days) after the eleventh dose of the second period, with a 105-day (15.0-week) gap between the two periods included in that span. In #267, SUVR rose by +0.079 (+7.2%) on day 22, 24 hours after the fourth weekly dose of the first period, and was near baseline on day 56, 672 hours (4 weeks) after the last dose of that period (+0.005, +0.4%). It rose again on day 99, 24 hours after the sixth and final dose of the second period (+0.047, +4.2%), by less than in the first period, and fell below baseline on day 163 (−0.055, −5.0%). The day 163 scan followed 11 doses (110 mg/kg cumulative) and was taken 1560 hours (65 days, 9.3 weeks) after the final dose, with a 34-day (4.9-week) gap between periods included in that span. In #406, SUVR did not change on day 23, 48 hours after the fourth dose of the first period (+0.002, +0.2%), or on day 65, 888 hours (5.3 weeks) after its last dose (+0.014, +1.2%). It fell on day 113, 48 hours after the sixth and final dose of the second period (dose 11 overall; −0.050, −4.4%), and remained below baseline on day 169 (−0.013, −1.2%). The day 169 scan followed 11 doses (110 mg/kg cumulative) and was taken 1392 hours (58 days, 8.3 weeks) after that dose, with a 48-day (6.9-week) gap between periods included in that span.

Across animals, the early increases on days 22–31 after the first dose (#258 +0.030, #267 +0.079, #406 +0.002) had resolved by days 56–65, 4–5 weeks after the last dose of the first period (+0.005, +0.005 and +0.014). Scans on days 99–177 in the second period were mixed (#267 +0.047 on day 99, #406 −0.050 on day 113, #258 −0.008 on day 177). SUVR was below baseline in all three animals on days 233 (#258, −0.027), 163 (#267, −0.055) and 169 (#406, −0.013), after 16, 11 and 11 doses (142, 110 and 110 mg/kg cumulative) and including gaps of 105, 34 and 48 days between the two dosing periods. These scans were taken 65 and 58 days after the final dose in #267 and #406, so off treatment, and 9 days after a dose in the ongoing second period of #258. Changes were similar in direction in WT (#267, #406) and PSEN1 (#258) animals.

Regional SUVR (Supplemental Fig. 16) followed the whole-brain pattern in each animal for grey matter, subcortical grey matter and amygdala–hippocampal formation, with two exceptions. In #267, amygdala–hippocampal SUVR stayed elevated on day 56, 672 hours after the last dose of the first period (+0.078), when whole-brain SUVR was near baseline. In #258, amygdala–hippocampal SUVR was higher than at baseline on day 177 (+0.020) although whole-brain SUVR was not, but it fell below baseline on day 233 (−0.028) like the other regions.

Decreases below baseline were largest in #267 on day 163 (grey matter −0.045, subcortical grey matter −0.119, amygdala–hippocampal formation −0.109). They were clearest in #406 on day 113, in all four regions (−0.050 to −0.081), and were still present on day 169 (−0.013 to −0.071). They were small in #258: in subcortical and amygdala–hippocampal SUVR_cb_ on day 59 (−0.015 and −0.023), in whole brain and grey matter on day 177 (−0.008 each), and in all four regions on day 233 (−0.024 to −0.039). In #267, no region fell below baseline before day 163.

*#258 (PSEN1).* On day 31, 72 hours after the fifth and last dose of the first period, there were modest increases in the cortex and, in the sagittal slice, along the dorsal cortex. By day 59, 744 hours after that dose, the map was close to zero apart from a small medial focus. On day 177, 48 hours after the seventh dose of the second period, the map was mixed. Increases were seen anteriorly along the dorsal cortex, in lateral cortex and in the ventral brainstem region, with small decreases in the dorsal midline and in part of the lateral cortex. This matches the regional finding that amygdala–hippocampal SUVR_cb_ was higher than baseline on this day while whole-brain SUVR was not. By day 233, 216 hours after the eleventh dose of the second period, the map was close to zero with scattered decreases and only faint lateral increases.

*#267 (WT).* The strongest and most widespread increases of the three animals were on day 22, 24 hours after the fourth weekly dose, with the lateral cortical surface, dorsal cortex and subcortical structures all affected. By day 56, 672 hours after the last dose of the first period, the map was near zero, although the amygdala–hippocampal region remained elevated (+0.078). On day 99, 24 hours after the sixth and final dose of the second period, the increases returned over the cortex and subcortical structures but were less intense than on day 22. On day 163, 1560 hours after the final dose, the cortex was grey (decreased) anteriorly and laterally, while increases persisted along the dorsal cortex and in the posterior fossa.

*#406 (WT).* Maps on day 23 (48 hours after the fourth dose) and day 65 (888 hours after the last dose of the first period) were close to zero, with only faint increases in lateral cortex and midline structures. On day 113, 48 hours after the sixth and final dose of the second period, large parts of the cortex were grey, consistent with the whole-brain decrease, with only small subcortical increases. On day 169, 1392 hours after the final dose, the map was mixed, with small increases in lateral and dorsal cortex and small decreases elsewhere.

ARIA-E

Hyperintensities consistent with ARIA-E were present in all three subjects (Fig. 6H–J), and their number and volume followed each animal's dosing history (lesion volumes are the summed volume of the segmented hyperintense regions in each scan). In #406, 8 lesions (total 4.4 mm³; largest 1.9 mm³) were present at the first scan, ~120 hours before the last dose of the first dosing period. After that dose, lesion burden fell to 5 lesions (2.8 mm³) at ~144 hours and 5 lesions (1.0 mm³) at ~696 hours. After dosing resumed, 3 lesions were present at ~888 hours (2.7 mm³, 48 hours after the sixth dose), with one lesion contributing 2.6 mm³ of this volume. Dosing was then discontinued, and a single 0.7 mm³ lesion remained at ~2,232 hours after resumption (~1,392 hours after the final dose). In #258, 3 lesions (7.5 mm³; largest 6.0 mm³) were present at the first scan, 72 hours after the final dose of the first period, falling to 2 lesions (1.0 mm³) at ~744 hours and none at ~1,392 hours. After dosing resumed and continued, 2 small lesions were present at ~1,056 hours (1.3 mm³; 48 hours after dose 7) and 2 at ~2,400 hours (0.9 mm³; 216 hours after dose 11). In #267, 12 lesions (2.3 mm³) were present at the first scan, ~144 hours before the last dose of the first period, followed by 9 lesions (3.9 mm³) at ~144 hours and 12 lesions (3.8 mm³) at ~672 hours after that dose. After dosing resumed, 11 lesions were present at ~936 hours (72 hours after the sixth and final dose), with the total volume rising to 16.2 mm³, mostly from one 9.4 mm³ lesion. Dosing was discontinued after this scan, and by ~1,560 hours after the final dose only 2 lesions (2.6 mm³) remained. Counts therefore decreased across scans in #406 and #258 (to 1 and 0 before resumption, respectively), whereas in #267 they stayed at 9–12 through the pause and the resumed period and fell only after dosing was discontinued; total volume in #267 peaked at the end-of-treatment scan.

Dosing and pauses

Treatment was paused in response to the hyperintensities in #406, #267, and #258 throughout the study and resumed in all three subjects. In #406, lesion burden fell from 8 lesions (4.4 mm³) at baseline to 5 lesions (1.0 mm³) during the dosing pause, rose to 3 lesions (~2.7 mm) after dosing resumed, and fell to a single 0.7 mm³ lesion by ~1,392 hours after the final dose. In #258, lesions fell from 3 (7.5 mm³) to none during the pause, then reappeared as 2 small lesions (≤1.3 mm³) after dosing resumed. In #267, lesion counts stayed at 9-12 through both the pause and the resumed dosing period, and total volume peaked at 16.2 mm³ at the end-of-treatment scan (mostly from one 9.4 mm³ lesion). By ~1,560 hours after the final dose, only 2 lesions (2.6 mm³) remained.

**Supplemental Figures**

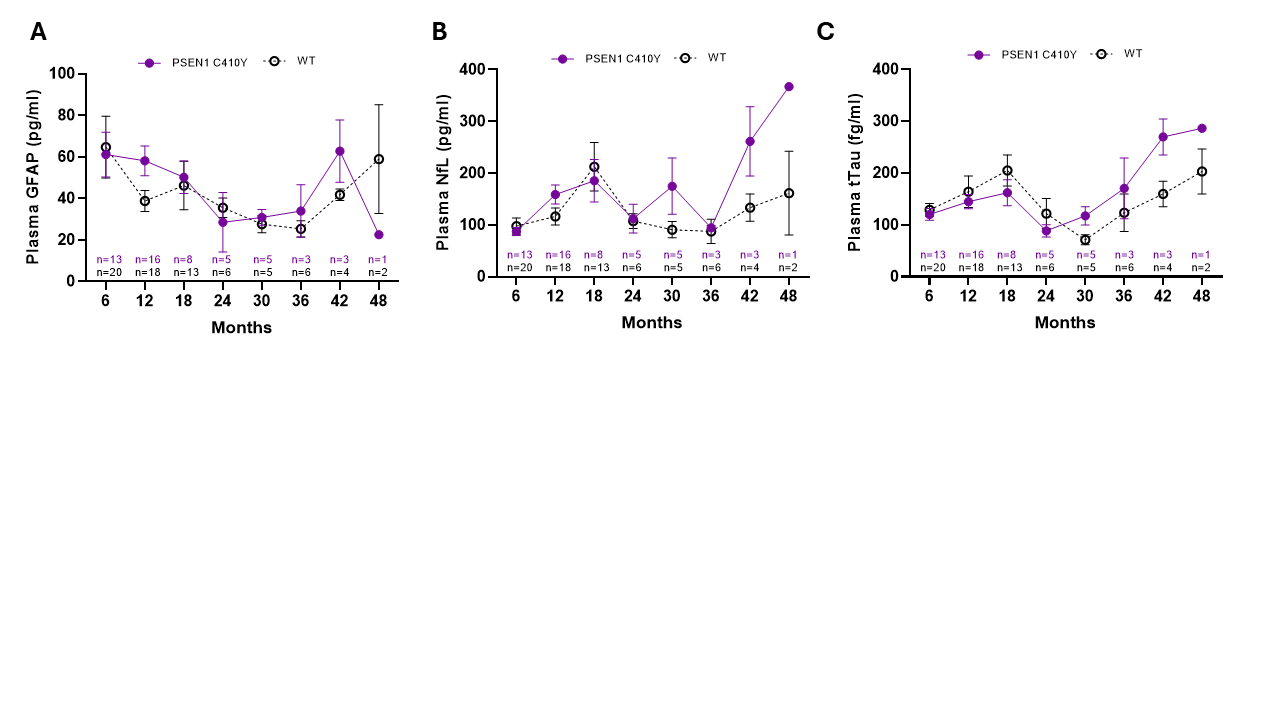
**Supplemental Figure 1**. Longitudinal plasma amyloid-beta trajectory of PSEN1 C410Y mutation carriers (purple) and WT controls (black) for A) plasma GFAP, B) plasma NfL, and C) plasma total tau. A modest trend of an increase with aging in NFL and total Tau was observed at 4 years of age.

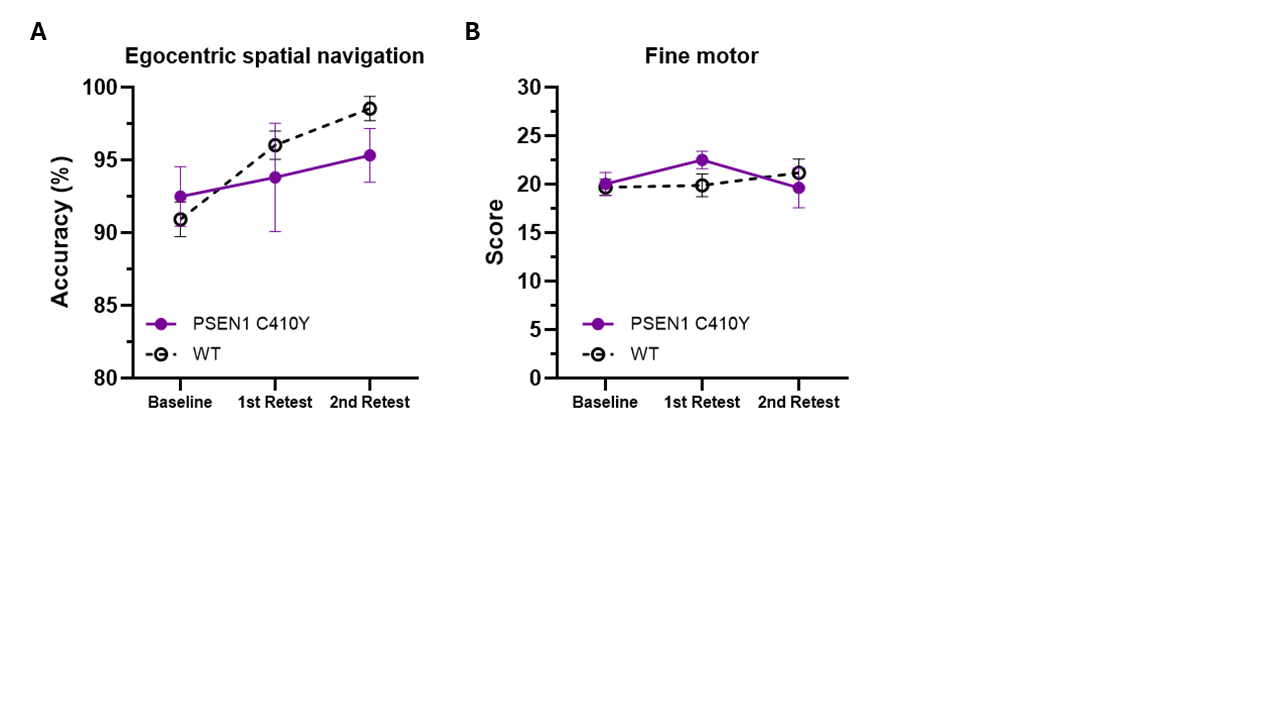

**Supplemental Figure 2.** Valley test. A) Egocentric spatial navigation ability did not differ between genotypes and showed improvement across longitudinal retest sessions. B) Fine motor ability did not differ between genotypes and remained consistent across longitudinal retest sessions.

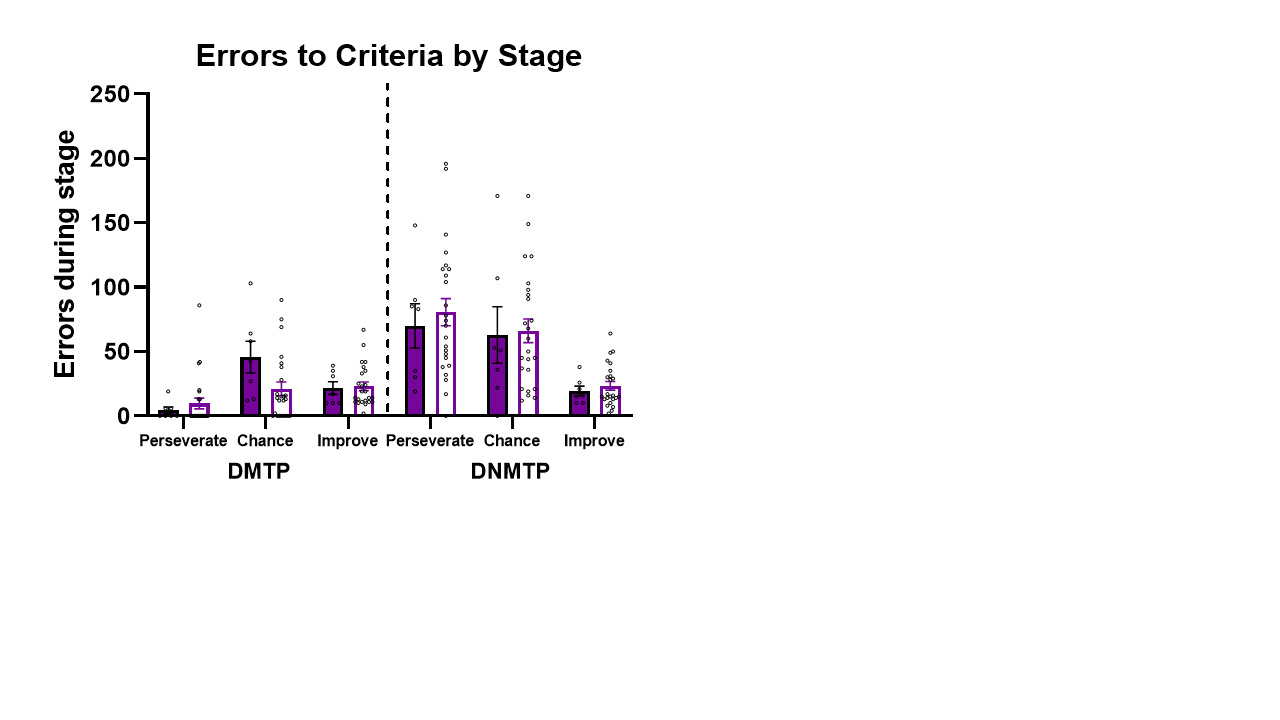

**Supplemental Figure 3**. Errors to criteria represented across learning stages of perseveration (below chance accuracy levels), chance (at chance accuracy levels), and improvement (above chance accuracy levels) in A) DMTP and B) DNMTP. PSEN1 (purple) and WT (black) did not differ in number of errors per learning stage; errors during the perseveration and chance stages increased for both genotypes in DNMTP relative to DMTP.

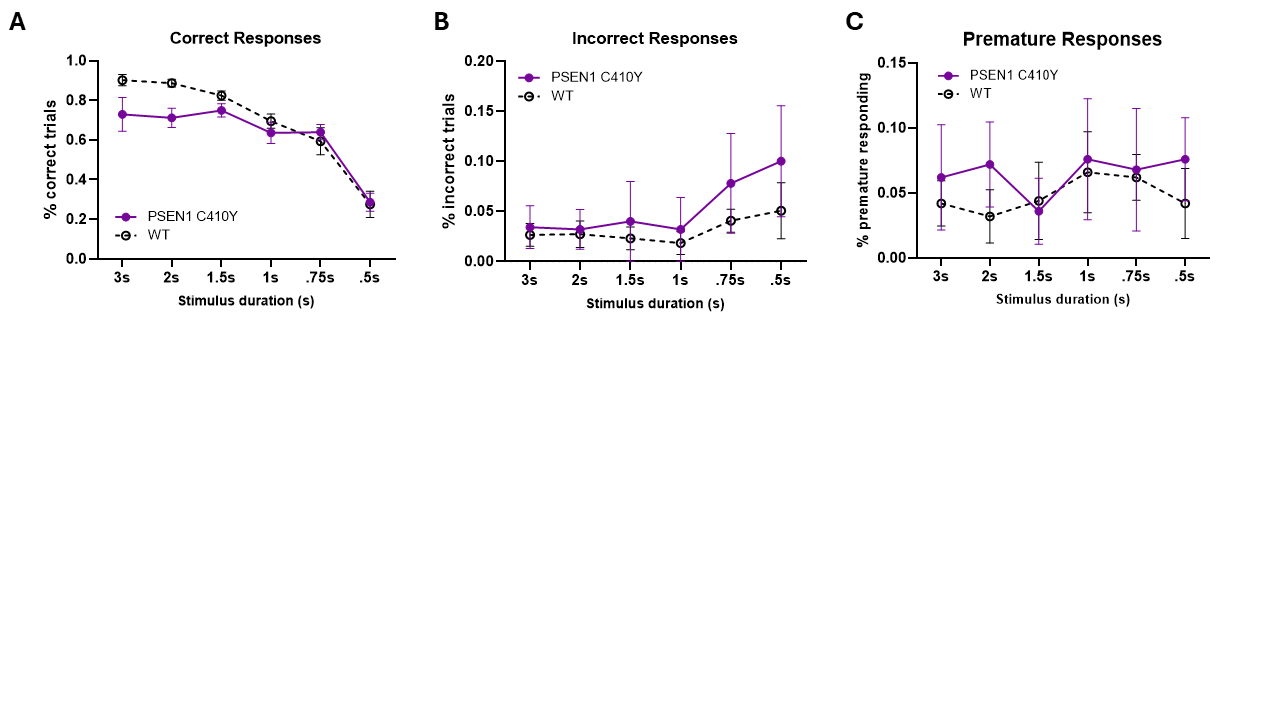

**Supplemental Figure 4.** Baseline 4CSRTT reaction time performance. A) Percentage of correct trials, B) incorrect trials, and C) premature responses over all completed trials.

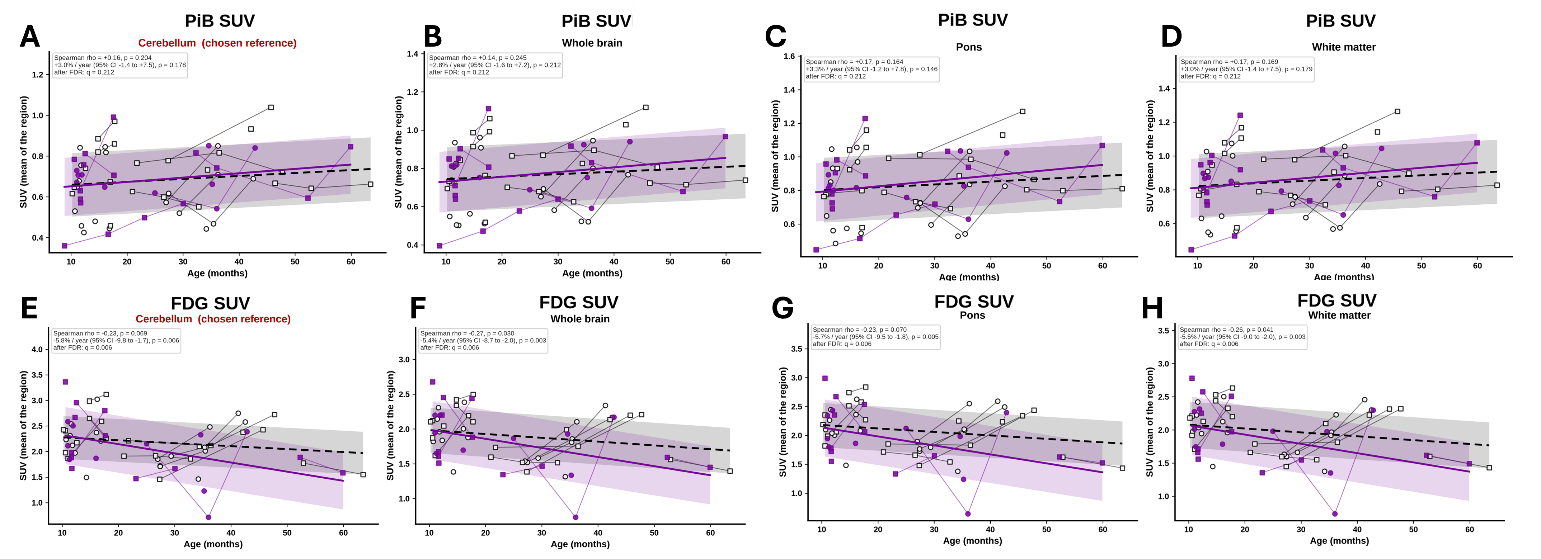

Supplemental Figure 5. **PiB and FDG SUV in each candidate reference region with respect to age in PSEN1 C410Y mutation carriers (purple) and WT controls (black).** A-D) PiB SUV (mean of the region) in the A) cerebellum (chosen reference), B) whole brain, C) pons, and D) white matter. E-H) FDG SUV (mean of the region) in the E) cerebellum (chosen reference), F) whole brain, G) pons, and H) white matter. Thick lines indicate the linear fit per group (solid purple, PSEN1 C410Y; dashed black, WT), shaded areas indicate ±1 SD of the scans around the line, and thin lines join repeated scans from the same animal. Circles indicate females and squares indicate males. Each panel reports the Spearman correlation with age (rho and p-value). The cerebellum was chosen as the reference region because neither PiB SUV (A) nor FDG SUV (E) was significantly correlated with age in the cerebellum (p>0.05).

Supplemental Figure 7. **Regional PiB SUVRcb (20-35 min) in PSEN1 C410Y mutation carriers (purple) and WT controls (white/black) binned by age.** PiB SUVR_cb_ is shown for A) whole brain, B) grey matter, C) subcortical grey matter, D) brainstem (midbrain, pons, and medulla), E) frontal cortex, F) temporal cortex, G) occipital cortex, H) insular cortex, I) parietal cortex, J) basal ganglia (striatum and globus pallidus), K) limbic region (hippocampal formation and amygdala), L) hypothalamus, and M) thalamus (with geniculate nuclei and subthalamus). Boxplots are depicted in age groups of 0-2 yr, 2-4 yr, and 4+ yr. Boxplots are shown for visualization only and no statistics were applied.

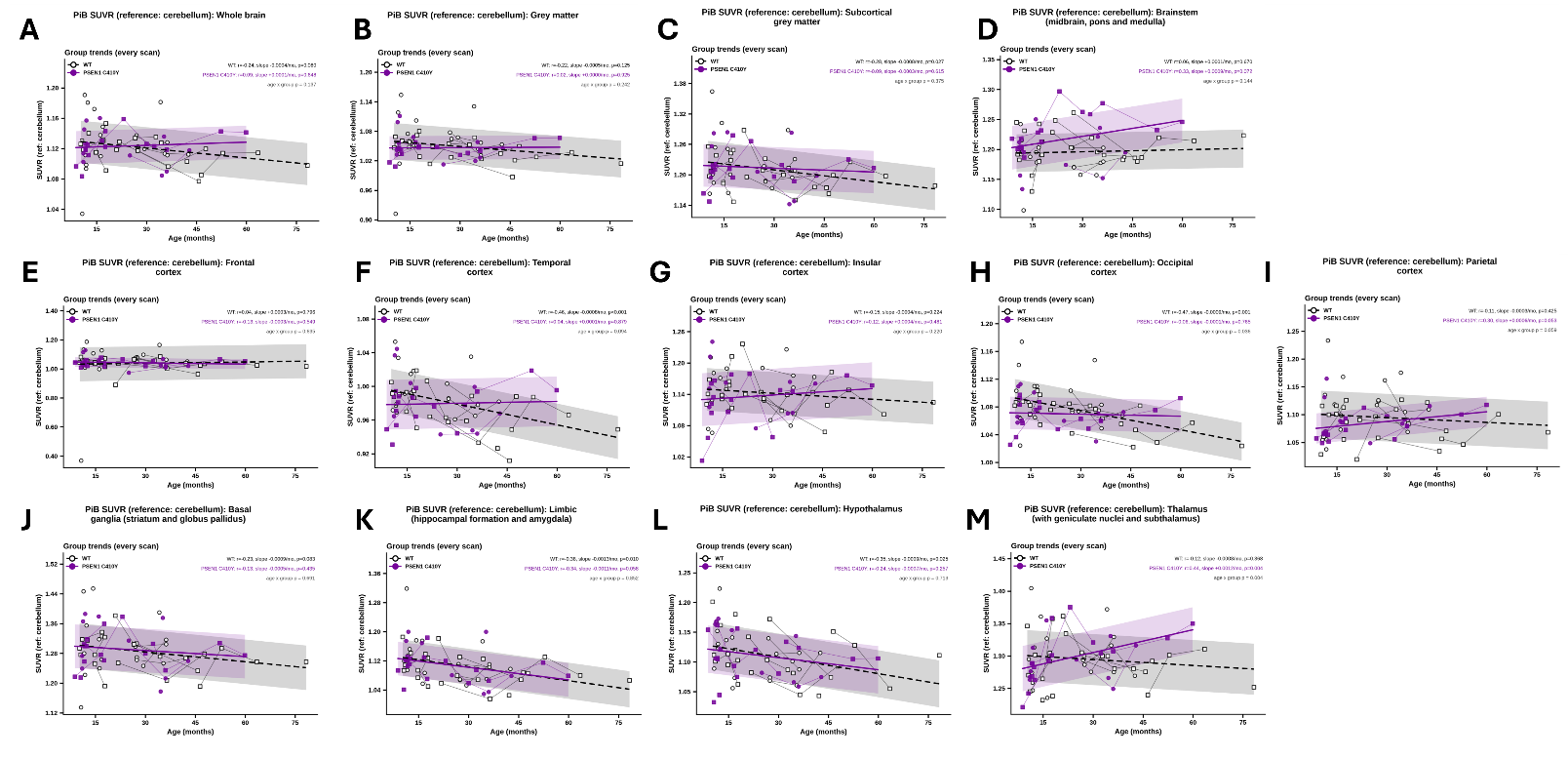

Supplemental Figure 8. **Regional PiB SUVRcb trajectories with age in PSEN1 C410Y mutation carriers (purple) and WT controls (black).** PiB SUVR_cb_ is plotted against age (months) for A) whole brain, B) grey matter, C) subcortical grey matter, D) brainstem (midbrain, pons, and medulla), E) frontal cortex, F) temporal cortex, G) insular cortex, H) occipital cortex, I) parietal cortex, J) basal ganglia (striatum and globus pallidus), K) limbic region (hippocampal formation and amygdala), L) hypothalamus, and M) thalamus (with geniculate nuclei and subthalamus). Thick lines indicate the linear fit per group (solid purple, PSEN1 C410Y; dashed black, WT), shaded areas indicate ±1 SD of the scans around the line, and thin lines join repeated scans from the same animal. Circles indicate females and squares indicate males. Each panel reports the correlation with age for each group (rho and p-value) and the age x group interaction p-value. Across regions, PiB SUVR_cb_ showed a significant increase with age in PSEN1 C410Y animals only in the thalamus (rho = 0.44, p<0.05), with no significant change in WT animals (rho = -0.12, p>0.05). In contrast, WT animals showed a significant decrease in PiB SUVR_cb_ with age in the subcortical grey matter (rho = -0.28, p<0.05), temporal cortex (rho = -0.46, p<0.05), occipital cortex (rho = -0.47, p<0.05), limbic region (rho = -0.38, p<0.05), and hypothalamus (rho = -0.35, p<0.05), with no significant change in PSEN1 C410Y animals in these regions (p>0.05). The age x group interaction was significant only in the occipital cortex and thalamus (p<0.05). No significant change with age was found in either genotype in the whole brain, grey matter, brainstem, frontal cortex, insular cortex, parietal cortex, or basal ganglia (p>0.05).

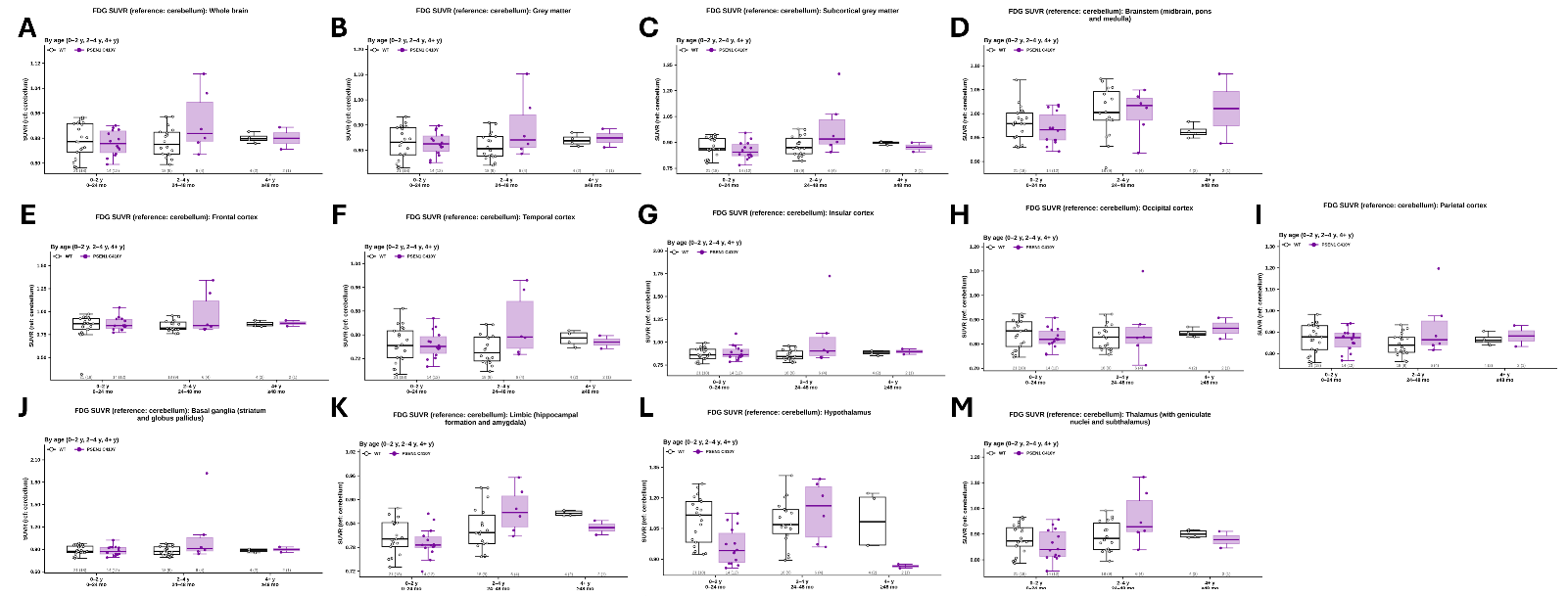

Supplemental Fig. 9**. Regional FDG SUVR_cb_ in PSEN1 C410Y mutation carriers (purple) and WT controls (white/black) binned by age.** FDG SUVR_cb_ is shown for A) whole brain, B) grey matter, C) subcortical grey matter, D) brainstem (midbrain, pons, and medulla), E) frontal cortex, F) temporal cortex, G) insular cortex, H) occipital cortex, I) parietal cortex, J) basal ganglia (striatum and globus pallidus), K) limbic region (hippocampal formation and amygdala), L) hypothalamus, and M) thalamus (with geniculate nuclei and subthalamus). Boxplots are depicted in age groups of 0-2 yr, 2-4 yr, and 4+ yr. Boxplots are shown for visualization only and no statistics were applied.
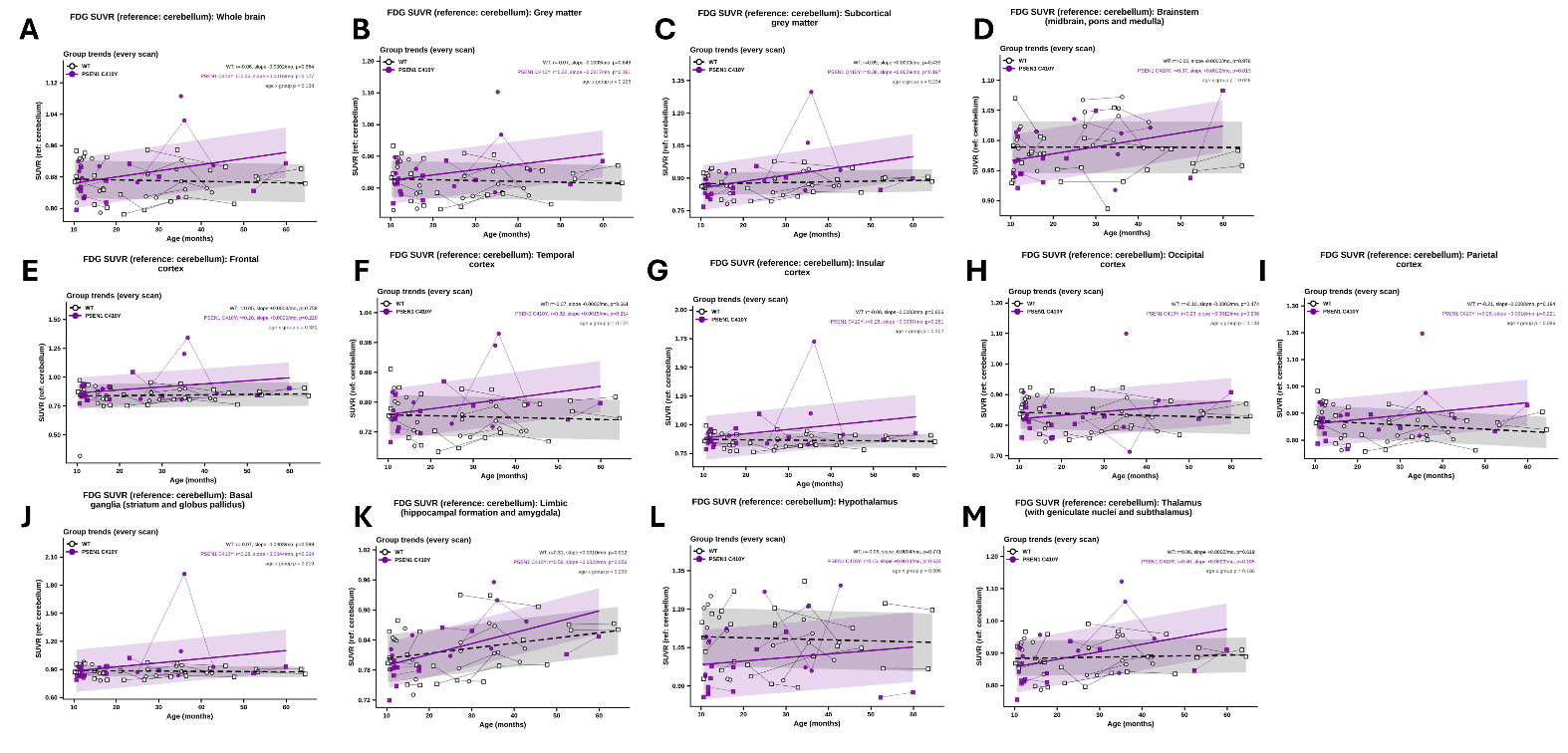

Supplemental Fig. 10. **Regional FDG SUVRcb trajectories with age in PSEN1 C410Y mutation carriers (purple) and WT controls (black).** FDG SUVR_cb_ is plotted against age (months) for A) whole brain, B) grey matter, C) subcortical grey matter, D) brainstem (midbrain, pons, and medulla), E) frontal cortex, F) temporal cortex, G) insular cortex, H) occipital cortex, I) parietal cortex, J) basal ganglia (striatum and globus pallidus), K) limbic region (hippocampal formation and amygdala), L) hypothalamus, and M) thalamus (with geniculate nuclei and subthalamus). Thick lines indicate the linear fit per group (solid purple, PSEN1 C410Y; dashed black, WT), shaded areas indicate ±1 SD of the scans around the line, and thin lines join repeated scans from the same animal. Circles indicate females and squares indicate males. Each panel reports the correlation with age for each group (rho and p-value) and the age x group interaction p-value. FDG SUVR_cb_ increased with age in PSEN1 C410Y animals only in the brainstem (rho = 0.37, p<0.05), with no significant change in WT animals (rho = 0, p>0.05) and a significant age x group interaction (p<0.05). In WT animals, FDG SUVR_cb_ increased with age in the limbic region (rho = 0.31, p<0.05). No significant change with age was found in either genotype in the remaining regions (p>0.05).

Supplemental Figure 11. Volumetrics Binned Age Box Plots

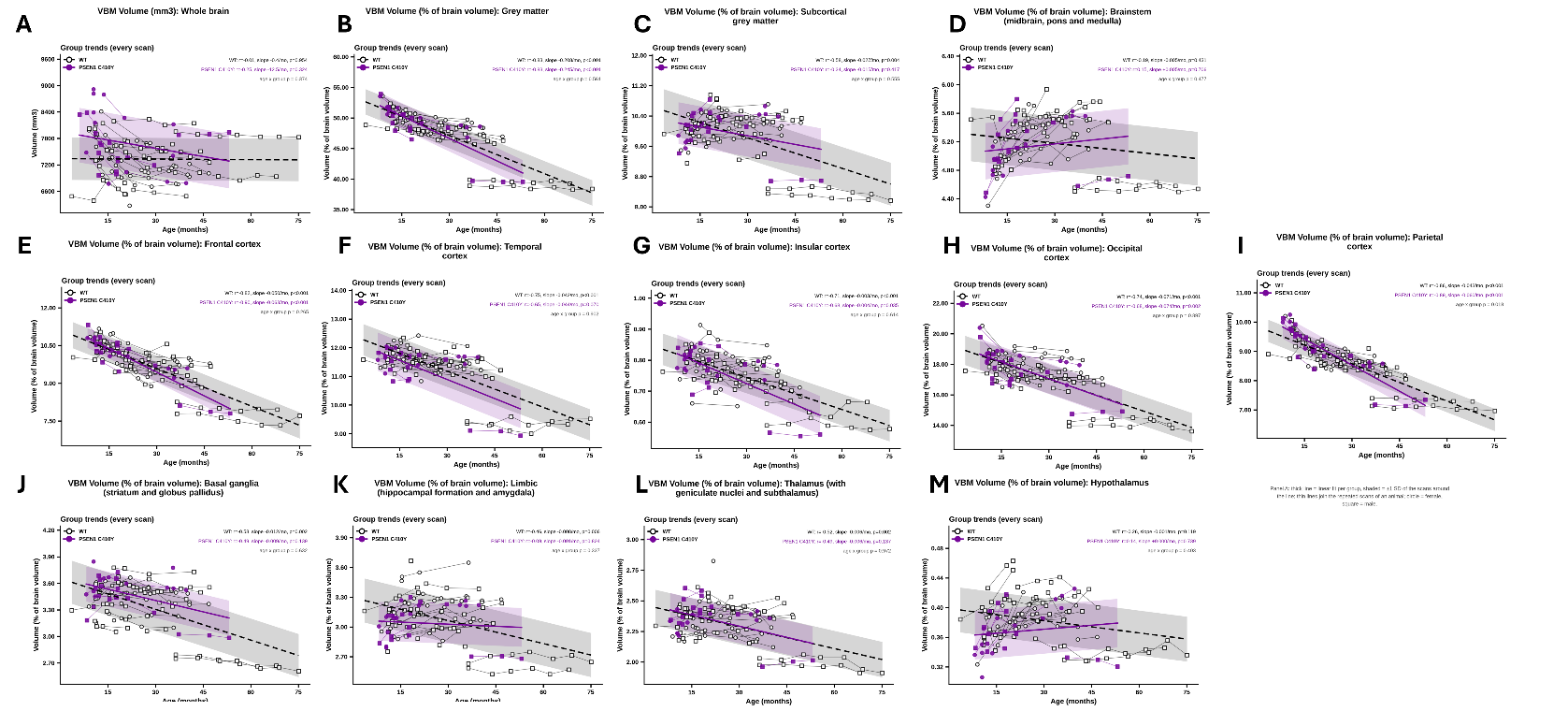

Supplemental Figure 12. Volumetrics Trend lines

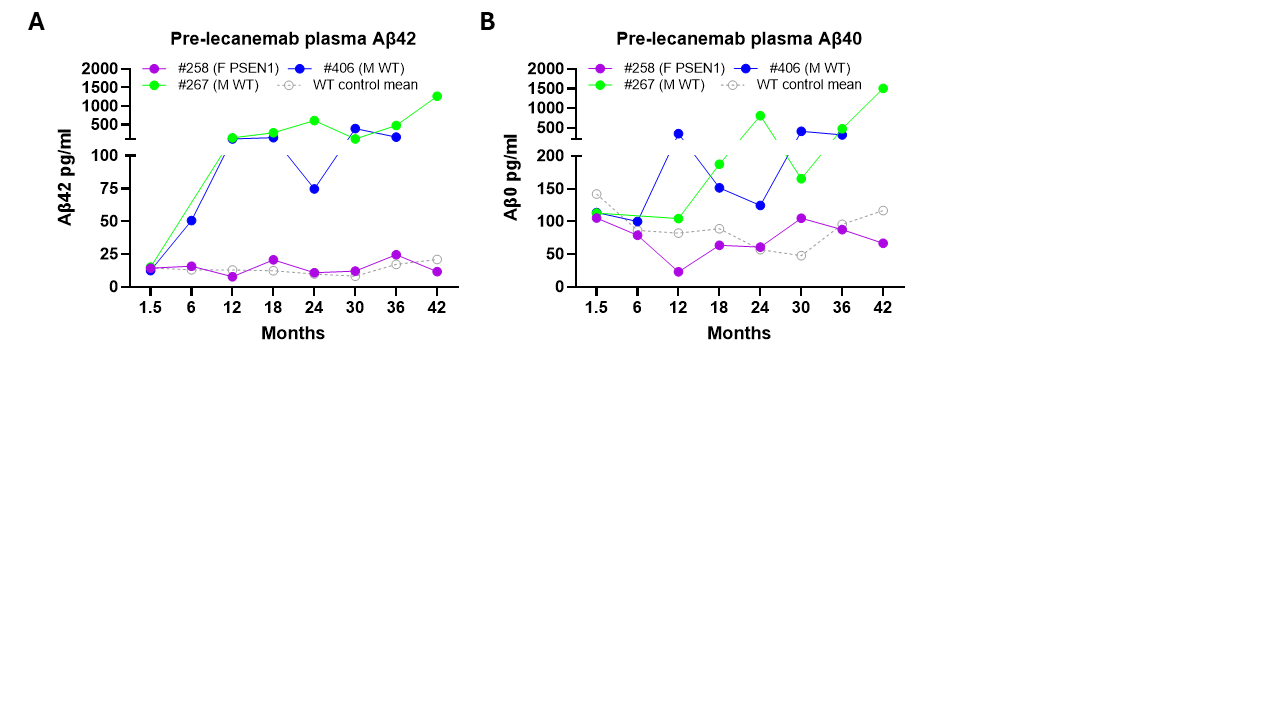

Supplemental Figure 13. Pre-treatment Aβ42 (A) and Aβ40 (B) levels of the candidate animals compared to WT control mean (n=23) expressed in pg/ml.

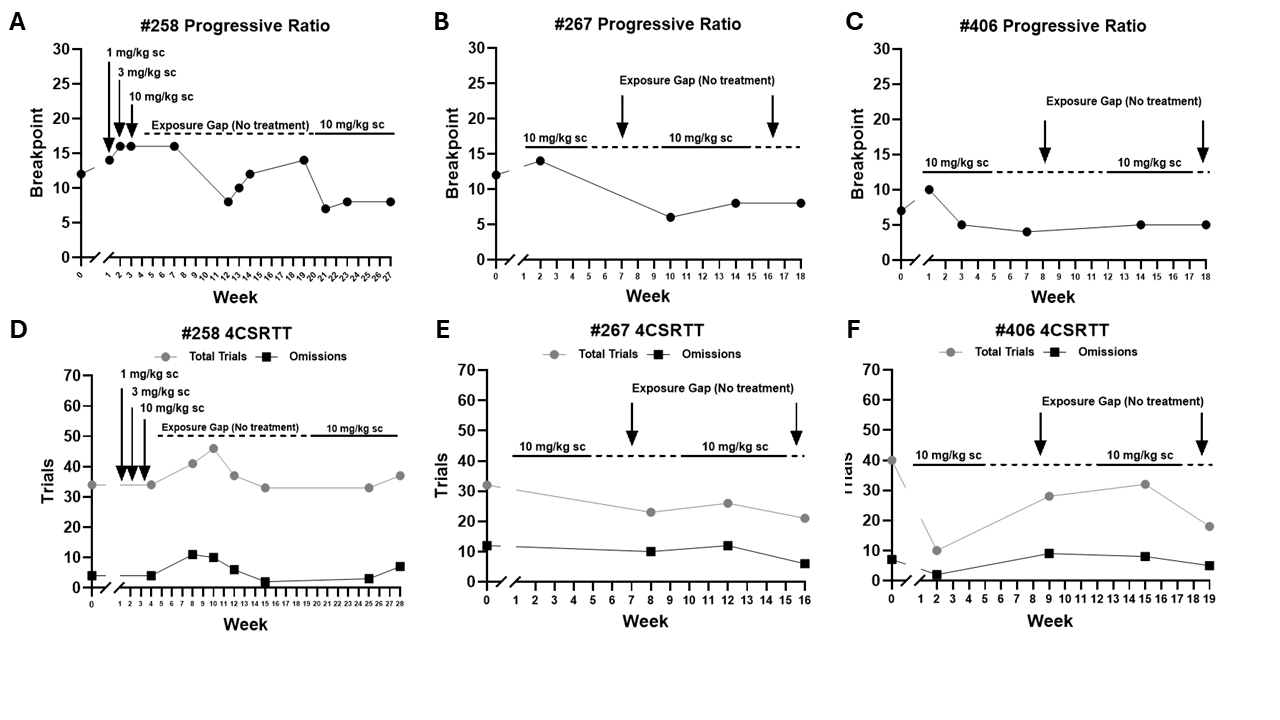

Supplemental Figure 14. Cognitive behavior performance of animals enrolled in lecanemab trials. Timepoint 0 represents annual pre-treatment task baseline. A-C) PR breakpoint ratio during treatment (solid line) and exposure gap (dashed line). D-F) 4CSRTT total trials and omissions during treatment and exposure gap.

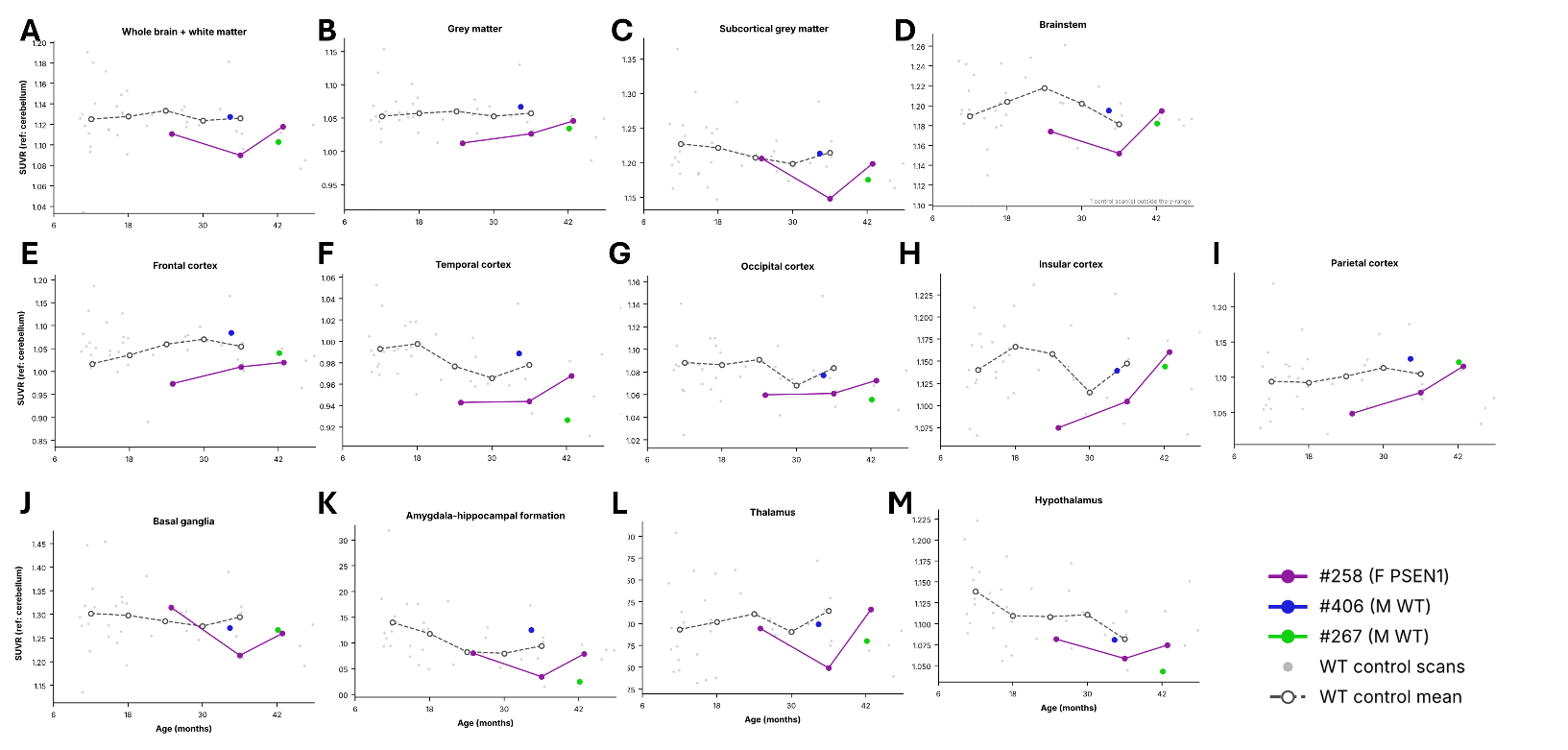

Figure 15. PiB SUVR_cb_ in animals enrolled in lecanemab trials pre-treatment compared to WT controls in the different regions of the brain.

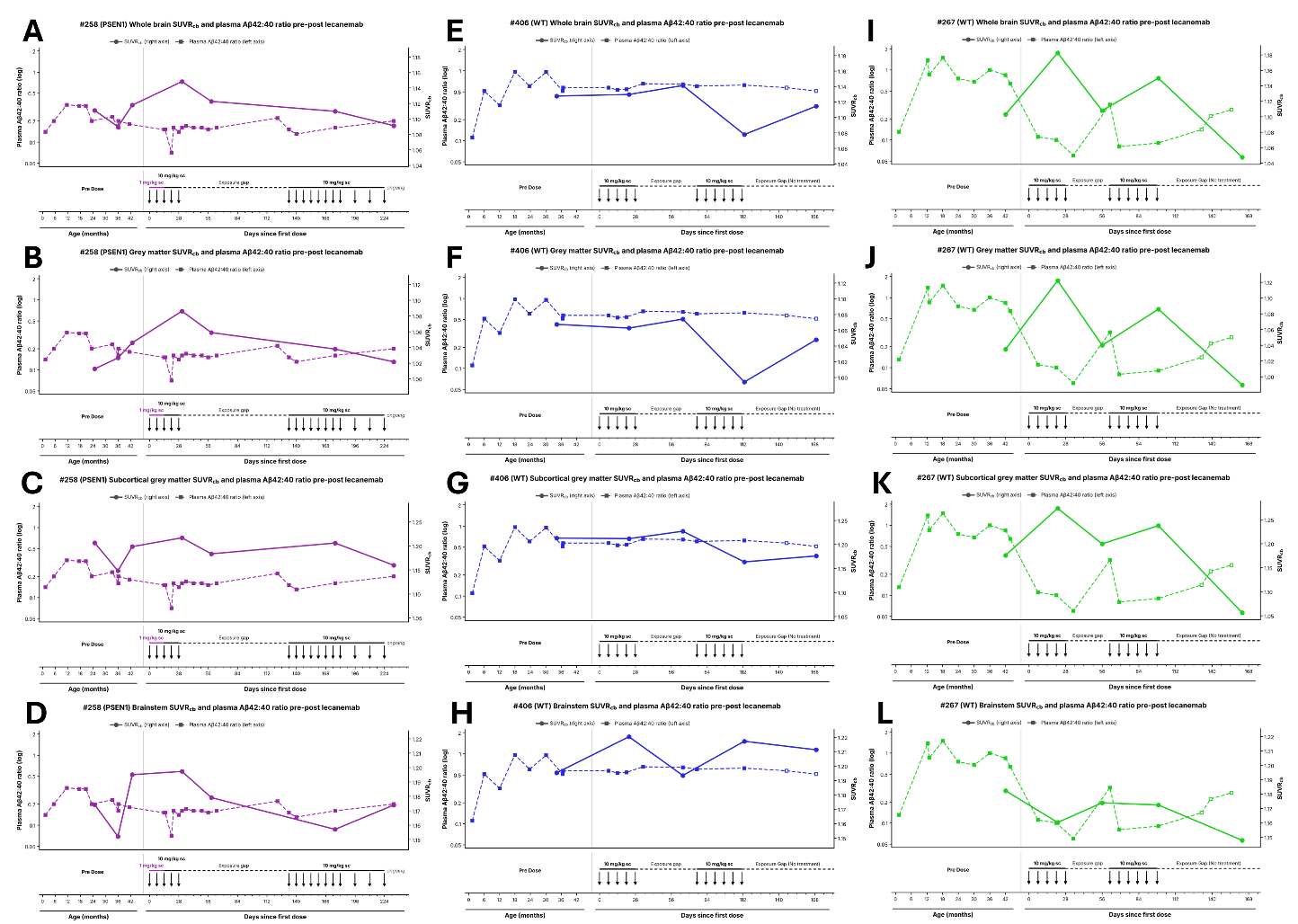

Supplemental Figure 16. **Longitudinal regional PiB SUVR and plasma Aβ42:40 before and after lecanemab treatment.** PiB SUVR with the cerebellum as the reference region (SUVRcb; solid line, right axis) and plasma Aβ42:40 ratio (dashed line, left axis, log scale) are shown for the female PSEN1 C410Y subject #258 (A–D, purple) and the male WT subjects #406 (E–H, blue) and #267 (I–L, green). Each row shows one region: whole brain (A, E, I), grey matter (B, F, J), subcortical grey matter (C, G, K), and brainstem (D, H, L). The x-axis shows age in months before the first dose and days since the first dose thereafter. Arrows in the timeline below each plot mark subcutaneous lecanemab doses. Subject #258 received two 1 mg/kg doses followed by three 10 mg/kg doses, an exposure gap, and a second period of 10 mg/kg dosing that is ongoing. Subjects #267 and #406 each received five 10 mg/kg doses, an exposure gap, and a second period of six 10 mg/kg doses, followed by a period without treatment. The SUVRcb axis is scaled separately for each region

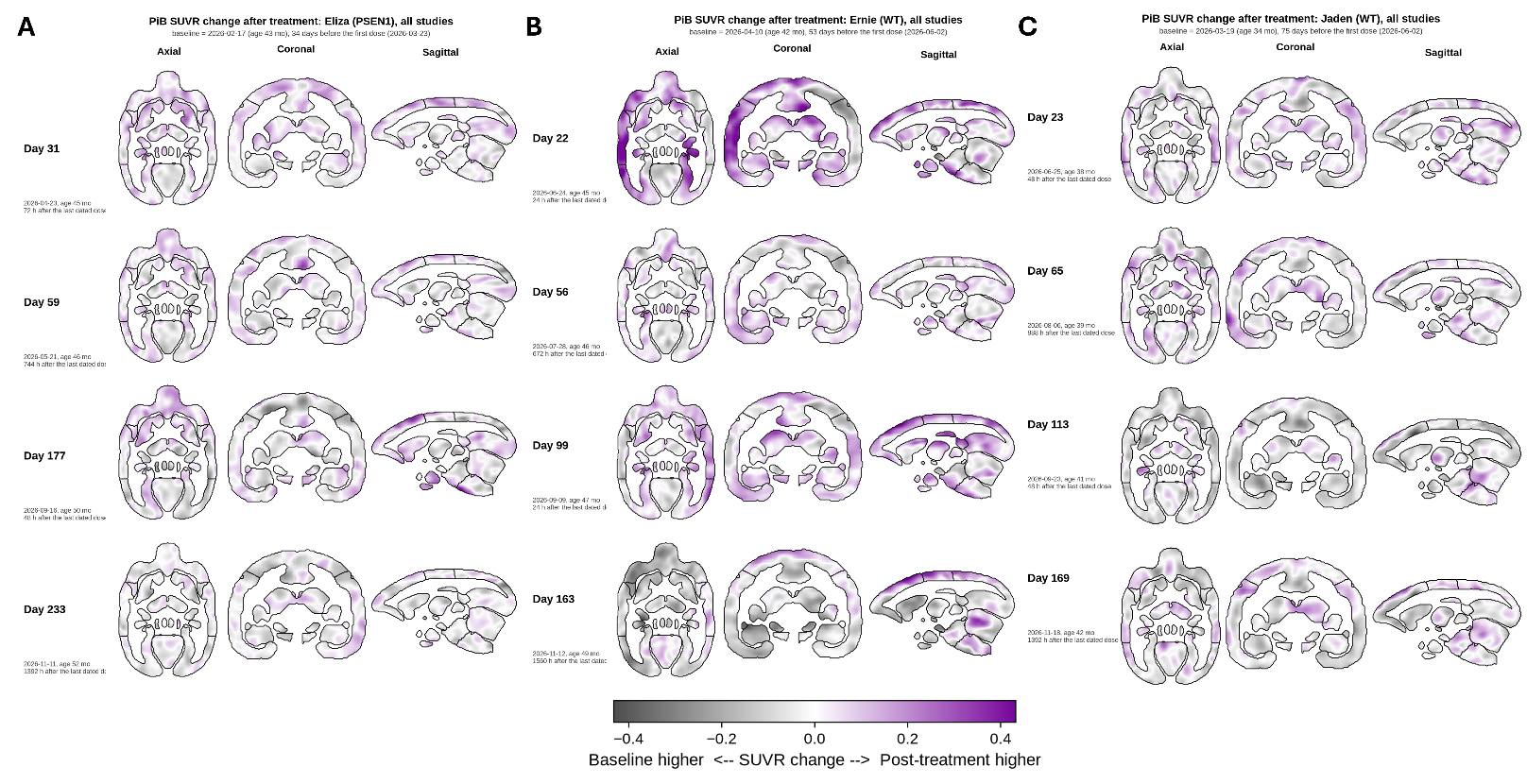

Supplemental Figure 17. PiB SUVR Pre-treatment vs. Each PiB scan Post-Treatment Difference Map for individual subjects. Colour shows SUVR at each post-treatment-start scan minus SUVR at the pre-treatment baseline scan (purple = higher than baseline, grey = lower)

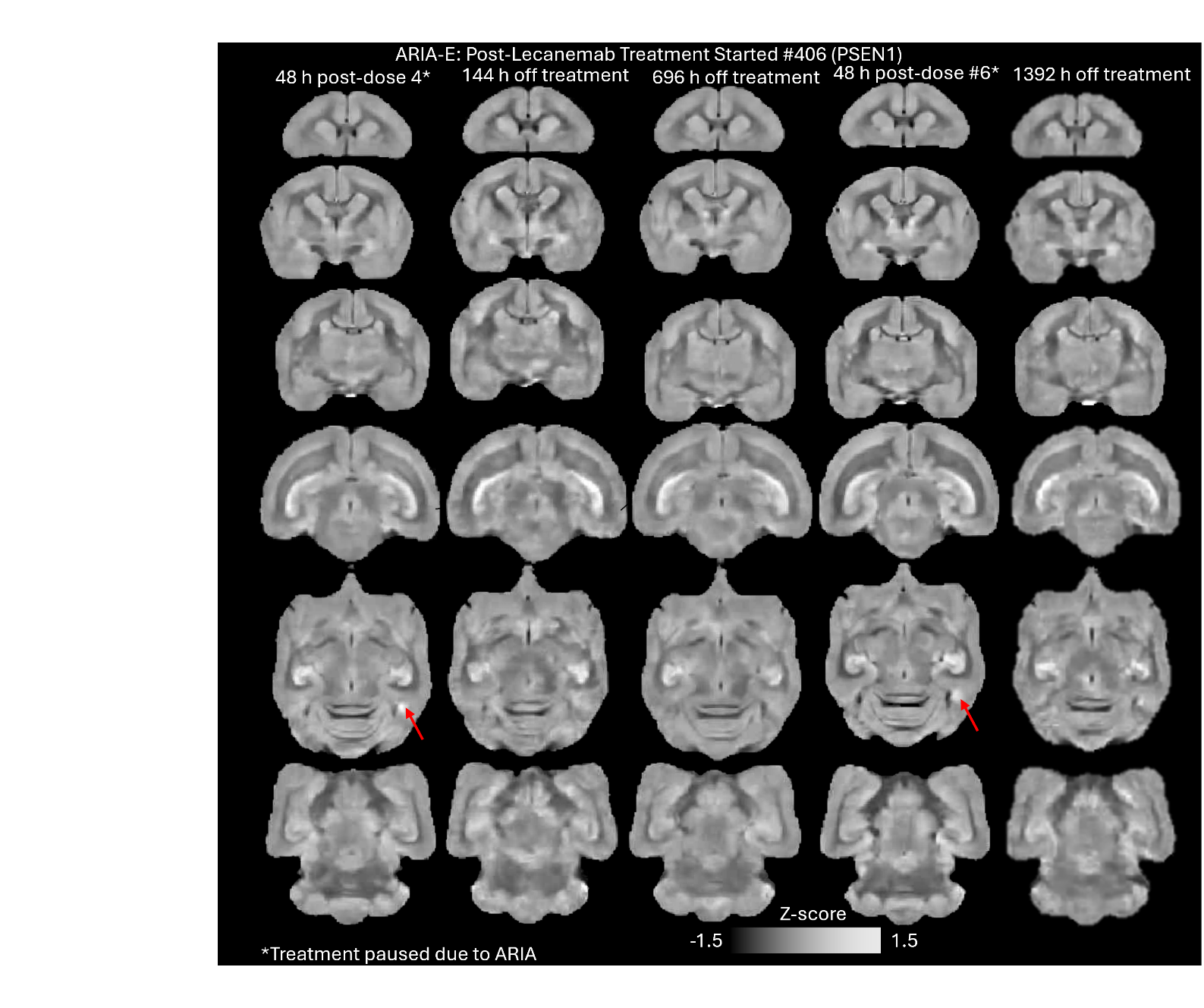

Supplemental Figure 18. MRI Assessment for ARIA in subject #406 using FISP to assess ARIA-E post- lecanemab treatment.

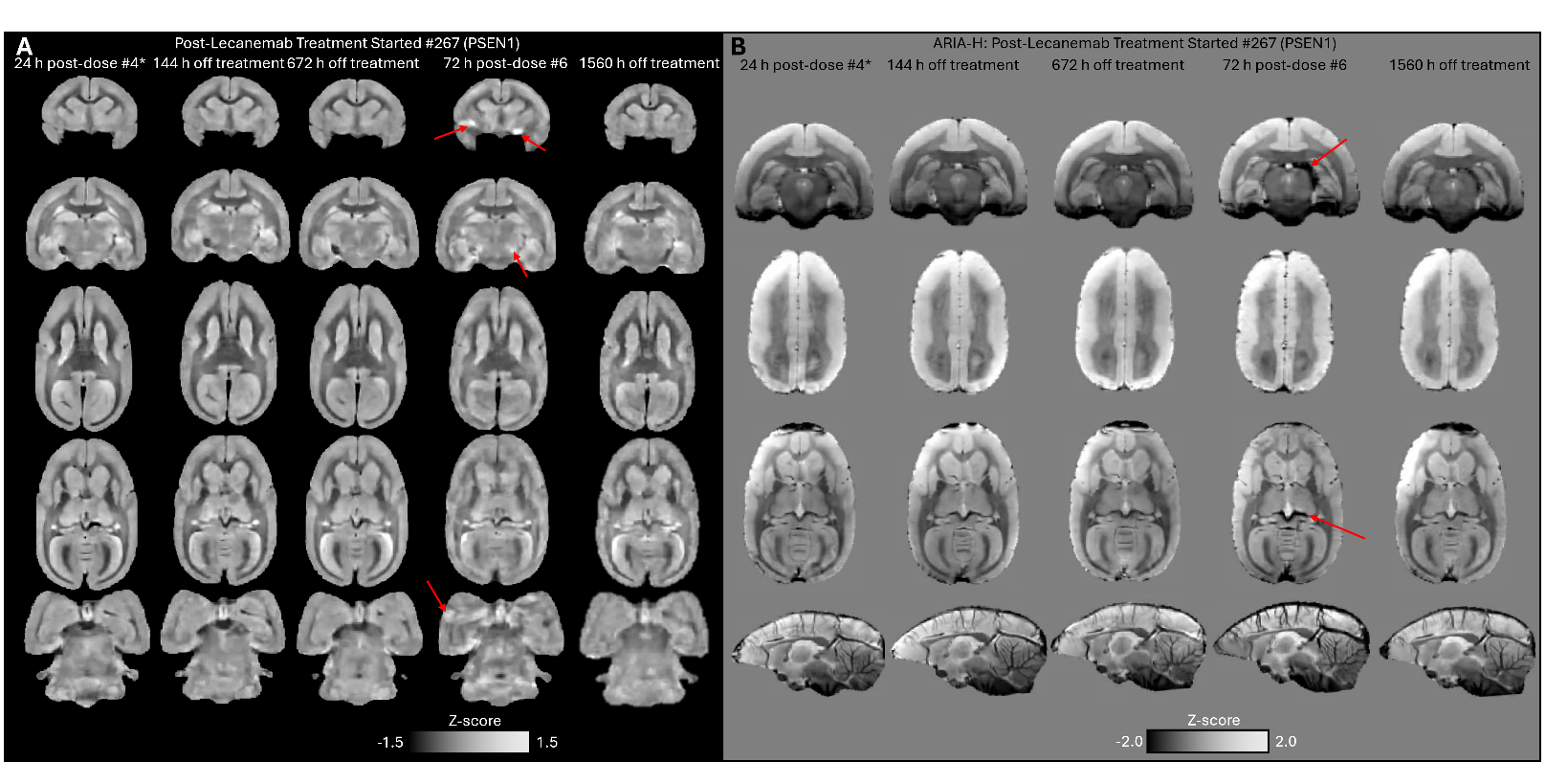

Supplemental Figure 19. MRI Assessment for ARIA in subject #267 using A) FISP to assess ARIA-E post- lecanemab treatment, and B) SWI to assess ARIA-H post-lecanemab treatment.

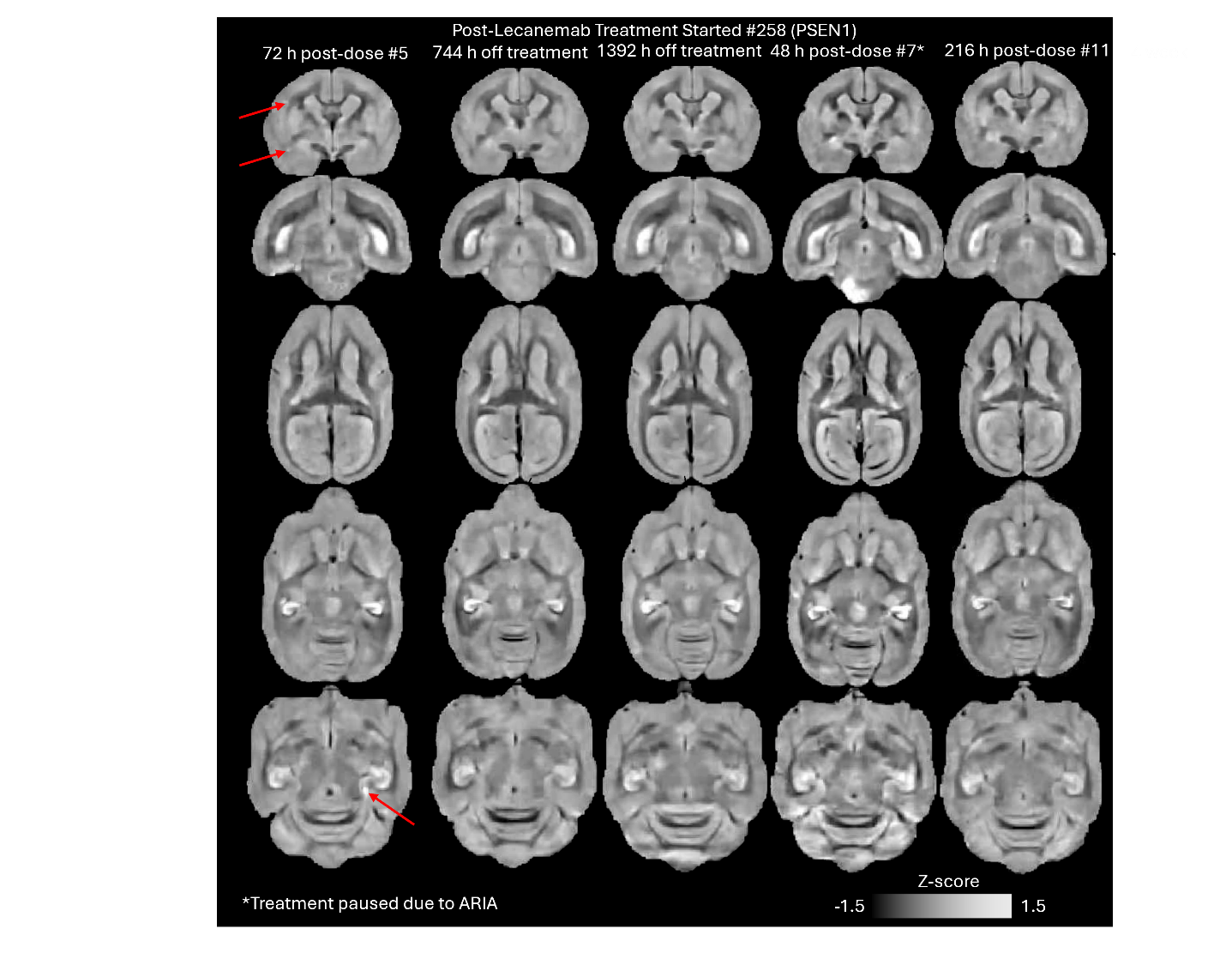

Supplemental Figure 20. MRI Assessment for ARIA in subject #258 using FISP to assess ARIA-E post- lecanemab treatment.
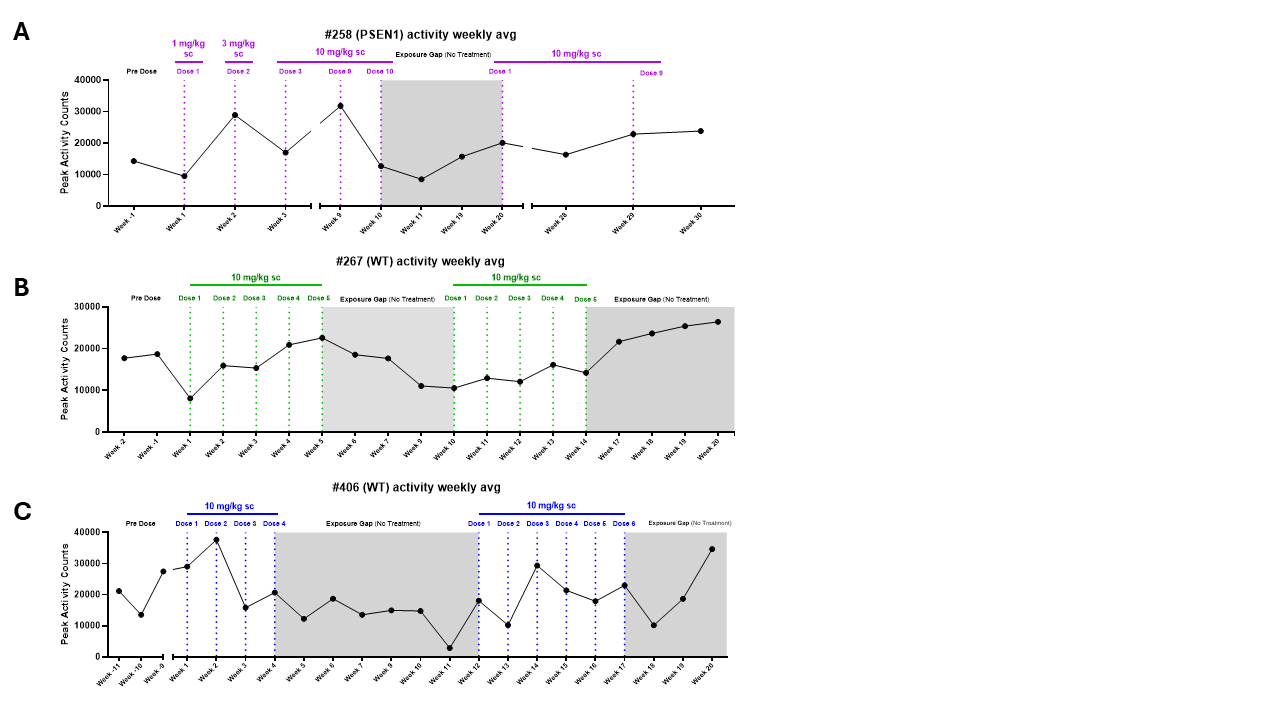

Supplemental Figure 21. A-C) Activity counts during peak activity period (6:00 – 7:00PM) prior to and during LEC treatment. A) PSEN1 female subject #258, B) WT male subject #267, C) WT male subject #406.

**A.**

| **F0 Male**  **KI +1** X WT/WT | **WT/+1** | **WT/KI** | **% KI** | **χ²** |
| --- | --- | --- | --- | --- |
|  | 10 | 9 | 47% | p=0.8 (NS) |

**B.**

| **F1+F2**  **WT/KI** X WT/WT | **WT/WT** | **WT/KI** | **% KI** | **χ²** |
| --- | --- | --- | --- | --- |
| Combined | 16 | 28 | ~64% | p=.07 |
| Maternal | 12 | 24 | ~67% | p=.046 |
| Paternal | 4 | 4 | 50% | p=1.0 (NS) |

**Supplemental Table 1**. KI mutation inheritance rate of offspring born from A) male founder (F0) animal and B) maternal and paternal (F1-2) C410Y mutation carriers.

|  | **FDG-PET** | **PiB-PET** | **MRI volumes** |
| --- | --- | --- | --- |
| **Regional analysis** | | | |
| Outcome | SUVR (cerebellum reference) | SUVR (cerebellum reference) | Regional volume, mm³ (left + right) |
| Regions tested, n | 13 | 13 | 13 |
| Model | Random-intercept mixed model (between- and within-animal age) | Random-intercept mixed model (between- and within-animal age) | Random-intercept mixed model (between- and within-animal age) |
| Mean age used for group difference, months | 22.5 | 20.9 | 22.6 |

**Supplemental Table 2.** Sample characteristics and regional-analysis details for the FDG-PET, PiB-PET and MRI volume analyses in PSEN1 C410Y and wild-type (WT) marmosets. MRI: bilateral volumes from T1-weighted sessions; repeated acquisitions on the same day were averaged into one session (122 acquisitions, 116 sessions). Treated animals contributed pre-treatment sessions only. Ages and scan periods refer to the sessions analysed. Volumes and SUVR are not corrected for overall brain size. PiB-PET: one animal had two PiB scans on the same day, both counted as scans. For the mixed models, the mean age is the mean of the animals’ mean ages (the group difference is evaluated at this age with within-animal age = 0); animals with ≥2 scans contribute to the within-animal terms.

| **#** | **ROI** | **Members** |
| --- | --- | --- |
| 1 | Whole brain | all atlas labels + white matter, pons and medulla masks |
| 2 | Grey matter | all 106 cortical areas |
| 3 | Subcortical grey matter | 18 subcortical structures (not the cerebellum or septum) |
| 4 | Brainstem | pons + medulla masks + superior/inferior colliculus, periaqueductal gray, substantia nigra |
| 5 | Frontal cortex | 28 areas |
| 6 | Temporal cortex | 29 areas |
| 7 | Parietal cortex | 26 areas |
| 8 | Occipital cortex | 17 areas |
| 9 | Insular cortex | 6 areas |
| 10 | Thalamus (with geniculate nuclei and subthalamus) | thalamus, zona incerta, subthalamus, medial and lateral geniculate |
| 11 | Hypothalamus | hypothalamus label |
| 12 | Limbic | hippocampal formation + amygdala |
| 13 | Basal ganglia | caudate, putamen, accumbens, globus pallidus |

**Supplemental Table 3. Anatomical ROIs Used For Analysis**

| **Tracer** | **Panel** | **Region** | **Spearman ρ (p)** | **Change in SUV per year, % of mean (95% CI)** | **p** |
| --- | --- | --- | --- | --- | --- |
| PiB | A | Cerebellum (chosen) | +0.16 (0.204) | +3.0 (−1.4, +7.5) | 0.178 |
| PiB | B | Whole brain | +0.14 (0.245) | +2.8 (−1.6, +7.2) | 0.212 |
| PiB | C | Pons | +0.17 (0.164) | +3.3 (−1.2, +7.8) | 0.146 |
| PiB | D | White matter | +0.17 (0.169) | +3.0 (−1.4, +7.5) | 0.179 |
| FDG | E | Cerebellum (chosen) | −0.23 (0.069) | −5.8 (−9.8, −1.7) | 0.006 |
| FDG | F | Whole brain | −0.27 (0.030) | −5.4 (−8.7, −2.0) | 0.003 |
| FDG | G | Pons | −0.23 (0.070) | −5.7 (−9.5, −1.8) | 0.005 |
| FDG | H | White matter | −0.26 (0.041) | −5.5 (−9.0, −2.0) | 0.003 |

**Supplemental Table 4.** SUV Reference Region assessment (Cerebellum, Pons, White Matter, and Whole Brain).

| **Region** | **WT rho (p)** | **PSEN1 rho (p)** | **Age x group p** |
| --- | --- | --- | --- |
| Whole brain | -0.24 (0.080) | 0.09 (0.648) | 0.137 |
| Grey matter | -0.22 (0.125) | 0.02 (0.925) | 0.242 |
| Subcortical grey matter | -0.28 (0.027) | -0.09 (0.615) | 0.375 |
| Brainstem | 0.06 (0.670) | 0.33 (0.072) | 0.144 |
| Frontal | 0.04 (0.796) | -0.13 (0.549) | 0.635 |
| Temporal | -0.46 (<0.001) | 0.04 (0.879) | 0.094 |
| Insular | -0.15 (0.224) | 0.12 (0.481) | 0.220 |
| Occipital | -0.47 (<0.001) | -0.06 (0.765) | 0.036 |
| Parietal | -0.11 (0.425) | 0.30 (0.053) | 0.059 |
| Basal ganglia | -0.23 (0.083) | -0.13 (0.435) | 0.691 |
| Limbic | -0.38 (0.010) | -0.34 (0.058) | 0.852 |
| Hypothalamus | -0.35 (0.025) | -0.24 (0.257) | 0.713 |
| Thalamus | -0.12 (0.368) | 0.44 (0.004) | 0.004 |

**Supplemental Table 4. Regional PiB SUVR_cb_ correlations with age in PSEN1 C410Y mutation carriers and WT controls.** Values are the correlation between PiB SUVRcb and age (rho) with the corresponding p-value in parentheses, reported separately for WT and PSEN1 C410Y animals. The final column reports the age x group interaction p-value. Correlations were calculated across all scans (see Supplemental Fig. 8 for the corresponding plots).

| **Target** | **Model Factor** | **Beta** | **StdErr** | **Tstat** | **Pvalue** |
| --- | --- | --- | --- | --- | --- |
| ACHE | (Intercept) | 0.199813 | 0.132897 | 1.503522 | 0.134688 |
| ACHE | sex | -0.09257 | 0.132795 | -0.6971 | 0.486755 |
| ACHE | age | -0.04643 | 0.023279 | -1.99434 | 0.047824 |
| ACHE | psen1 | -0.30734 | 0.162052 | -1.89654 | 0.059703 |
| ACHE | plate | 0.055637 | 0.141812 | 0.392328 | 0.695341 |
| ARSA | (Intercept) | -0.15094 | 0.284178 | -0.53114 | 0.596066 |
| ARSA | sex | -0.14621 | 0.265429 | -0.55086 | 0.582504 |
| ARSA | age | -0.04417 | 0.057865 | -0.76333 | 0.446395 |
| ARSA | psen1 | 0.382761 | 0.342802 | 1.116566 | 0.265864 |
| ARSA | plate | 0.528337 | 0.305328 | 1.730392 | 0.0855 |
| AÎ²38 | (Intercept) | -0.42682 | 0.846253 | -0.50437 | 0.6147 |
| AÎ²38 | sex | 1.40287 | 0.807697 | 1.736877 | 0.084346 |
| AÎ²38 | age | 0.233298 | 0.167182 | 1.395472 | 0.164819 |
| AÎ²38 | psen1 | -2.02369 | 1.013465 | -1.9968 | 0.047553 |
| AÎ²38 | plate | -1.34393 | 0.904452 | -1.4859 | 0.139285 |
| AÎ²40 | (Intercept) | -0.34792 | 0.335259 | -1.03777 | 0.300951 |
| AÎ²40 | sex | 0.160402 | 0.320954 | 0.499766 | 0.617931 |
| AÎ²40 | age | 0.115558 | 0.065819 | 1.755683 | 0.081068 |
| AÎ²40 | psen1 | -0.72338 | 0.401559 | -1.80143 | 0.07353 |
| AÎ²40 | plate | 0.11093 | 0.358217 | 0.309673 | 0.757215 |
| AÎ²42 | (Intercept) | -0.85793 | 0.460067 | -1.8648 | 0.064052 |
| AÎ²42 | sex | 0.68403 | 0.489009 | 1.398809 | 0.163818 |
| AÎ²42 | age | 0.056622 | 0.063762 | 0.88802 | 0.375871 |
| AÎ²42 | psen1 | -0.04558 | 0.586742 | -0.07768 | 0.938181 |
| AÎ²42 | plate | 0.349956 | 0.479316 | 0.730115 | 0.466394 |
| BACE1 | (Intercept) | 0.120673 | 0.084415 | 1.429526 | 0.154815 |
| BACE1 | sex | -0.01936 | 0.081704 | -0.23694 | 0.813008 |
| BACE1 | age | -0.05637 | 0.016161 | -3.4878 | 0.00063 |
| BACE1 | psen1 | -0.34403 | 0.101333 | -3.39499 | 0.000867 |
| BACE1 | plate | 0.269594 | 0.090152 | 2.990444 | 0.003229 |
| BD-pTau-181 | (Intercept) | -0.40039 | 0.272371 | -1.47 | 0.143537 |
| BD-pTau-181 | sex | -0.38444 | 0.261633 | -1.46939 | 0.143702 |
| BD-pTau-181 | age | 0.03838 | 0.05308 | 0.723049 | 0.470712 |
| BD-pTau-181 | psen1 | 0.670322 | 0.326372 | 2.053862 | 0.041627 |
| BD-pTau-181 | plate | 0.738934 | 0.290958 | 2.539657 | 0.012056 |
| BD-pTau-217 | (Intercept) | -0.44746 | 0.132396 | -3.37973 | 0.000913 |
| BD-pTau-217 | sex | 0.060083 | 0.125712 | 0.47794 | 0.633349 |
| BD-pTau-217 | age | 0.118117 | 0.026413 | 4.47187 | 1.47E-05 |
| BD-pTau-217 | psen1 | 0.306295 | 0.158612 | 1.931102 | 0.055249 |
| BD-pTau-217 | plate | -0.00642 | 0.141598 | -0.04536 | 0.96388 |
| BD-pTau-231 | (Intercept) | -0.46537 | 0.154682 | -3.00858 | 0.003053 |
| BD-pTau-231 | sex | -0.0304 | 0.148218 | -0.20507 | 0.837779 |
| BD-pTau-231 | age | 0.08903 | 0.030308 | 2.937491 | 0.003801 |
| BD-pTau-231 | psen1 | 0.391194 | 0.185288 | 2.111281 | 0.036312 |
| BD-pTau-231 | plate | 0.266725 | 0.165263 | 1.613944 | 0.108522 |
| CALB2 | (Intercept) | 0.226966 | 0.221188 | 1.026126 | 0.306391 |
| CALB2 | sex | -0.23571 | 0.218164 | -1.08042 | 0.28159 |
| CALB2 | age | 0.021976 | 0.040277 | 0.545626 | 0.586087 |
| CALB2 | psen1 | 0.301241 | 0.267685 | 1.125355 | 0.262134 |
| CALB2 | plate | -0.44989 | 0.236169 | -1.90495 | 0.058592 |
| CCL4 | (Intercept) | -0.15454 | 0.272181 | -0.56777 | 0.570993 |
| CCL4 | sex | -0.21756 | 0.273732 | -0.7948 | 0.427915 |
| CCL4 | age | 0.076315 | 0.04671 | 1.633823 | 0.104275 |
| CCL4 | psen1 | -0.07674 | 0.333263 | -0.23028 | 0.818168 |
| CCL4 | plate | 0.06269 | 0.290257 | 0.21598 | 0.82928 |
| CD40LG | (Intercept) | 0.521136 | 0.430124 | 1.211595 | 0.227465 |
| CD40LG | sex | -0.43542 | 0.401746 | -1.08381 | 0.280089 |
| CD40LG | age | -0.17141 | 0.087583 | -1.95713 | 0.052084 |
| CD40LG | psen1 | -1.05897 | 0.518855 | -2.04098 | 0.042906 |
| CD40LG | plate | 0.888122 | 0.462136 | 1.921775 | 0.056423 |
| CD63 | (Intercept) | 0.00322 | 0.25091 | 0.012833 | 0.989777 |
| CD63 | sex | -0.06212 | 0.248618 | -0.24988 | 0.803003 |
| CD63 | age | 0.030357 | 0.045086 | 0.673318 | 0.501723 |
| CD63 | psen1 | -0.28254 | 0.304423 | -0.92811 | 0.354758 |
| CD63 | plate | 0.065108 | 0.267868 | 0.243061 | 0.808271 |
| CNTN2 | (Intercept) | 4.493203 | 1.111568 | 4.042219 | 8.23E-05 |
| CNTN2 | sex | -2.92629 | 1.127294 | -2.59585 | 0.010319 |
| CNTN2 | age | -0.54929 | 0.185516 | -2.96089 | 0.003538 |
| CNTN2 | psen1 | -3.07782 | 1.368723 | -2.24868 | 0.025907 |
| CNTN2 | plate | -0.71984 | 1.183903 | -0.60802 | 0.544039 |
| DDC | (Intercept) | 0.162969 | 0.15961 | 1.021043 | 0.308785 |
| DDC | sex | -0.21469 | 0.153559 | -1.39808 | 0.164035 |
| DDC | age | -0.07971 | 0.030995 | -2.5718 | 0.011033 |
| DDC | psen1 | -0.03515 | 0.191309 | -0.18376 | 0.854437 |
| DDC | plate | 0.375616 | 0.170489 | 2.203165 | 0.029021 |
| ENO2 | (Intercept) | -0.79861 | 0.190831 | -4.18491 | 4.71E-05 |
| ENO2 | sex | -0.05546 | 0.180352 | -0.30753 | 0.758846 |
| ENO2 | age | 0.094403 | 0.038366 | 2.460606 | 0.01494 |
| ENO2 | psen1 | -0.3005 | 0.228854 | -1.31307 | 0.191052 |
| ENO2 | plate | 1.179115 | 0.204279 | 5.77207 | 3.99E-08 |
| FABP3 | (Intercept) | 0.163467 | 0.231819 | 0.705147 | 0.48175 |
| FABP3 | sex | -0.25313 | 0.217766 | -1.16238 | 0.246825 |
| FABP3 | age | -0.06219 | 0.046977 | -1.32377 | 0.187478 |
| FABP3 | psen1 | 0.313026 | 0.278692 | 1.123196 | 0.263047 |
| FABP3 | plate | 0.179738 | 0.248566 | 0.723101 | 0.47068 |
| FGF2 | (Intercept) | 0.244492 | 0.282415 | 0.865719 | 0.387949 |
| FGF2 | sex | -0.29968 | 0.263782 | -1.13608 | 0.257633 |
| FGF2 | age | -0.02438 | 0.057506 | -0.42396 | 0.672168 |
| FGF2 | psen1 | -0.02015 | 0.340674 | -0.05913 | 0.95292 |
| FGF2 | plate | -0.05678 | 0.303434 | -0.18711 | 0.85181 |
| FLT1 | (Intercept) | 0.45168 | 0.188763 | 2.392837 | 0.017885 |
| FLT1 | sex | -0.41415 | 0.17631 | -2.34897 | 0.020055 |
| FLT1 | age | -0.08117 | 0.038437 | -2.11177 | 0.036269 |
| FLT1 | psen1 | -0.45973 | 0.227704 | -2.01899 | 0.045168 |
| FLT1 | plate | 0.166021 | 0.202812 | 0.818597 | 0.414242 |
| GDI1 | (Intercept) | 0.111647 | 0.132069 | 0.845372 | 0.399173 |
| GDI1 | sex | -0.11187 | 0.123355 | -0.9069 | 0.365831 |
| GDI1 | age | 0.011137 | 0.026892 | 0.414121 | 0.679344 |
| GDI1 | psen1 | 0.273363 | 0.159313 | 1.715883 | 0.088131 |
| GDI1 | plate | -0.33429 | 0.141898 | -2.35586 | 0.019699 |
| GFAP | (Intercept) | 0.173371 | 0.214981 | 0.806449 | 0.421189 |
| GFAP | sex | 0.267315 | 0.214358 | 1.247051 | 0.214213 |
| GFAP | age | -0.10133 | 0.037908 | -2.67308 | 0.0083 |
| GFAP | psen1 | -0.01498 | 0.261798 | -0.05721 | 0.954446 |
| GFAP | plate | 0.000834 | 0.229438 | 0.003637 | 0.997103 |
| GOT1 | (Intercept) | -0.03938 | 0.175093 | -0.22489 | 0.822357 |
| GOT1 | sex | -0.2629 | 0.167948 | -1.56538 | 0.119481 |
| GOT1 | age | -0.0321 | 0.034231 | -0.93778 | 0.349779 |
| GOT1 | psen1 | 0.263713 | 0.209763 | 1.2572 | 0.210525 |
| GOT1 | plate | 0.455637 | 0.187057 | 2.435818 | 0.015963 |
| HBA1 | (Intercept) | 1.842515 | 0.587487 | 3.136265 | 0.002039 |
| HBA1 | sex | -1.02737 | 0.548727 | -1.87228 | 0.063004 |
| HBA1 | age | -0.47854 | 0.119626 | -4.00033 | 9.67E-05 |
| HBA1 | psen1 | 0.175981 | 0.708681 | 0.248322 | 0.804206 |
| HBA1 | plate | 0.320558 | 0.631211 | 0.507846 | 0.612265 |
| HTT | (Intercept) | 0.879553 | 0.287678 | 3.057424 | 0.00262 |
| HTT | sex | -0.45937 | 0.268698 | -1.7096 | 0.089291 |
| HTT | age | -0.28991 | 0.058578 | -4.94912 | 1.88E-06 |
| HTT | psen1 | 0.507711 | 0.347023 | 1.463047 | 0.145429 |
| HTT | plate | 0.262162 | 0.309089 | 0.848177 | 0.397615 |
| IGFBP7 | (Intercept) | -0.19552 | 0.07125 | -2.74416 | 0.006764 |
| IGFBP7 | sex | 0.183701 | 0.066549 | 2.760396 | 0.006452 |
| IGFBP7 | age | 0.030058 | 0.014508 | 2.071819 | 0.039897 |
| IGFBP7 | psen1 | 0.089153 | 0.085948 | 1.037298 | 0.301172 |
| IGFBP7 | plate | -0.00271 | 0.076552 | -0.03537 | 0.971833 |
| IL16 | (Intercept) | 0.242755 | 0.147512 | 1.645661 | 0.101809 |
| IL16 | sex | -0.19352 | 0.13778 | -1.40455 | 0.162106 |
| IL16 | age | -0.08351 | 0.030037 | -2.7804 | 0.006085 |
| IL16 | psen1 | 0.236153 | 0.177943 | 1.327131 | 0.186368 |
| IL16 | plate | 0.125316 | 0.158491 | 0.790681 | 0.430308 |
| IL17A | (Intercept) | -0.39895 | 0.369957 | -1.07837 | 0.2825 |
| IL17A | sex | -0.19839 | 0.358505 | -0.55339 | 0.580776 |
| IL17A | age | 0.029322 | 0.070622 | 0.415204 | 0.678552 |
| IL17A | psen1 | 0.196527 | 0.444271 | 0.442359 | 0.658831 |
| IL17A | plate | 0.683603 | 0.395093 | 1.730236 | 0.085529 |
| IL1B | (Intercept) | 1.749607 | 0.513175 | 3.40938 | 0.000825 |
| IL1B | sex | -0.81721 | 0.479318 | -1.70494 | 0.090159 |
| IL1B | age | -0.31101 | 0.104494 | -2.97631 | 0.003374 |
| IL1B | psen1 | -0.87974 | 0.619038 | -1.42114 | 0.157233 |
| IL1B | plate | -0.54417 | 0.551368 | -0.98694 | 0.325169 |
| KLK6 | (Intercept) | 0.167316 | 0.174722 | 0.95761 | 0.339713 |
| KLK6 | sex | -0.16102 | 0.173235 | -0.9295 | 0.354041 |
| KLK6 | age | -0.01681 | 0.031338 | -0.53656 | 0.592324 |
| KLK6 | psen1 | 0.412647 | 0.212062 | 1.945877 | 0.053433 |
| KLK6 | plate | -0.19466 | 0.186527 | -1.0436 | 0.298252 |
| NEFH | (Intercept) | -0.60565 | 0.293261 | -2.06521 | 0.040527 |
| NEFH | sex | -0.25447 | 0.290748 | -0.87522 | 0.382777 |
| NEFH | age | 0.2617 | 0.052607 | 4.974602 | 1.68E-06 |
| NEFH | psen1 | 0.236628 | 0.355923 | 0.664829 | 0.507123 |
| NEFH | plate | -0.18365 | 0.313076 | -0.58661 | 0.558296 |
| NEFL | (Intercept) | -1.05715 | 0.287132 | -3.68177 | 0.000317 |
| NEFL | sex | 0.011657 | 0.282283 | 0.041295 | 0.967113 |
| NEFL | age | 0.288957 | 0.052769 | 5.47587 | 1.67E-07 |
| NEFL | psen1 | 0.603159 | 0.346906 | 1.738679 | 0.084027 |
| NEFL | plate | 0.116464 | 0.306598 | 0.37986 | 0.704556 |
| NGF | (Intercept) | -0.32074 | 0.152876 | -2.09805 | 0.037482 |
| NGF | sex | 0.357696 | 0.148838 | 2.403265 | 0.017401 |
| NGF | age | 0.07255 | 0.02884 | 2.515598 | 0.012876 |
| NGF | psen1 | 0.261088 | 0.183893 | 1.419781 | 0.157629 |
| NGF | plate | -0.26888 | 0.163254 | -1.64702 | 0.10153 |
| NPTX1 | (Intercept) | 0.03503 | 0.086236 | 0.406207 | 0.685137 |
| NPTX1 | sex | 0.161208 | 0.082348 | 1.957651 | 0.052022 |
| NPTX1 | age | -0.01199 | 0.01702 | -0.70444 | 0.48219 |
| NPTX1 | psen1 | -0.20004 | 0.103276 | -1.93689 | 0.054531 |
| NPTX1 | plate | -0.11486 | 0.092162 | -1.24624 | 0.214508 |
| NPTX2 | (Intercept) | 0.44138 | 0.158701 | 2.781208 | 0.006071 |
| NPTX2 | sex | -0.61783 | 0.148231 | -4.16804 | 5.03E-05 |
| NPTX2 | age | -0.0015 | 0.032315 | -0.04626 | 0.963157 |
| NPTX2 | psen1 | -0.09387 | 0.19144 | -0.49035 | 0.624564 |
| NPTX2 | plate | -0.16462 | 0.170512 | -0.96545 | 0.335785 |
| NPTXR | (Intercept) | 0.341218 | 0.189138 | 1.804071 | 0.073113 |
| NPTXR | sex | 0.12999 | 0.184687 | 0.703839 | 0.482562 |
| NPTXR | age | -0.07235 | 0.035406 | -2.04346 | 0.042657 |
| NPTXR | psen1 | -0.27545 | 0.227789 | -1.20925 | 0.22836 |
| NPTXR | plate | -0.23819 | 0.201973 | -1.17931 | 0.240036 |
| NPY | (Intercept) | -0.83862 | 0.36424 | -2.30238 | 0.02261 |
| NPY | sex | 0.075825 | 0.360628 | 0.210258 | 0.833735 |
| NPY | age | 0.223897 | 0.065602 | 3.412977 | 0.000815 |
| NPY | psen1 | 0.118362 | 0.441727 | 0.267953 | 0.789083 |
| NPY | plate | 0.222208 | 0.388869 | 0.571421 | 0.568521 |
| NRGN | (Intercept) | 0.428879 | 0.252458 | 1.698811 | 0.091311 |
| NRGN | sex | -0.17027 | 0.235802 | -0.7221 | 0.471296 |
| NRGN | age | -0.1319 | 0.051406 | -2.56581 | 0.011217 |
| NRGN | psen1 | -0.49205 | 0.304538 | -1.61571 | 0.10814 |
| NRGN | plate | 0.371451 | 0.271248 | 1.369417 | 0.1728 |
| Oligo-SNCA | (Intercept) | 1.482445 | 0.664882 | 2.229638 | 0.027172 |
| Oligo-SNCA | sex | -0.79534 | 0.621016 | -1.28071 | 0.202162 |
| Oligo-SNCA | age | -0.43994 | 0.135386 | -3.24956 | 0.001411 |
| Oligo-SNCA | psen1 | 0.473599 | 0.802041 | 0.590492 | 0.555699 |
| Oligo-SNCA | plate | 0.421768 | 0.714366 | 0.590409 | 0.555754 |
| PARK7 | (Intercept) | -0.41505 | 0.35988 | -1.15331 | 0.250513 |
| PARK7 | sex | -0.39818 | 0.336137 | -1.18457 | 0.237955 |
| PARK7 | age | -0.15607 | 0.07328 | -2.12976 | 0.034731 |
| PARK7 | psen1 | 1.231591 | 0.43412 | 2.836983 | 0.005148 |
| PARK7 | plate | 1.688869 | 0.386664 | 4.367792 | 2.25E-05 |
| PDGFRB | (Intercept) | -0.25697 | 0.379504 | -0.67713 | 0.499306 |
| PDGFRB | sex | -0.27495 | 0.38319 | -0.71752 | 0.474106 |
| PDGFRB | age | 0.001794 | 0.064281 | 0.02791 | 0.977769 |
| PDGFRB | psen1 | 1.032363 | 0.465905 | 2.215824 | 0.028124 |
| PDGFRB | plate | 0.397614 | 0.404494 | 0.982992 | 0.327105 |
| PDLIM5 | (Intercept) | 0.508597 | 0.293905 | 1.730481 | 0.085485 |
| PDLIM5 | sex | 0.153371 | 0.289333 | 0.530084 | 0.596793 |
| PDLIM5 | age | -0.18206 | 0.05381 | -3.38335 | 0.000902 |
| PDLIM5 | psen1 | -0.14765 | 0.355334 | -0.41553 | 0.678311 |
| PDLIM5 | plate | -0.04892 | 0.313824 | -0.15587 | 0.876333 |
| PGF | (Intercept) | 0.152017 | 0.112995 | 1.34534 | 0.180431 |
| PGF | sex | 0.114698 | 0.106612 | 1.075848 | 0.283625 |
| PGF | age | 0.006657 | 0.022773 | 0.292311 | 0.77043 |
| PGF | psen1 | -0.26896 | 0.135584 | -1.98368 | 0.049013 |
| PGF | plate | -0.35639 | 0.121007 | -2.94519 | 0.003712 |
| PGK1 | (Intercept) | 0.335858 | 0.425904 | 0.788577 | 0.431533 |
| PGK1 | sex | -0.37967 | 0.397805 | -0.95441 | 0.341325 |
| PGK1 | age | -0.24296 | 0.086724 | -2.8015 | 0.005719 |
| PGK1 | psen1 | 0.821168 | 0.513764 | 1.598338 | 0.111953 |
| PGK1 | plate | 0.893279 | 0.457602 | 1.952089 | 0.052684 |
| PRDX6 | (Intercept) | 0.556523 | 0.398401 | 1.396891 | 0.164393 |
| PRDX6 | sex | -0.56958 | 0.372117 | -1.53065 | 0.127844 |
| PRDX6 | age | -0.38133 | 0.081124 | -4.70061 | 5.59E-06 |
| PRDX6 | psen1 | 0.535396 | 0.480588 | 1.114044 | 0.266942 |
| PRDX6 | plate | 1.54236 | 0.428053 | 3.603203 | 0.00042 |
| pSNCA-129 | (Intercept) | 0.69749 | 0.330775 | 2.108651 | 0.036542 |
| pSNCA-129 | sex | -0.50751 | 0.308952 | -1.64269 | 0.102423 |
| pSNCA-129 | age | -0.23212 | 0.067354 | -3.44628 | 0.000727 |
| pSNCA-129 | psen1 | 0.171685 | 0.399012 | 0.430276 | 0.667577 |
| pSNCA-129 | plate | 0.53424 | 0.355394 | 1.503234 | 0.134762 |
| RUVBL2 | (Intercept) | -0.04611 | 0.205788 | -0.22406 | 0.822996 |
| RUVBL2 | sex | -0.19897 | 0.194896 | -1.02092 | 0.308842 |
| RUVBL2 | age | -0.1085 | 0.041237 | -2.63107 | 0.009349 |
| RUVBL2 | psen1 | 0.344911 | 0.246655 | 1.398356 | 0.163954 |
| RUVBL2 | plate | 0.817717 | 0.220193 | 3.713633 | 0.000282 |
| S100B | (Intercept) | 0.659282 | 0.78321 | 0.841769 | 0.401181 |
| S100B | sex | -0.6188 | 0.894661 | -0.69166 | 0.490159 |
| S100B | age | -0.12934 | 0.072421 | -1.78594 | 0.076015 |
| S100B | psen1 | -1.53891 | 1.05693 | -1.45601 | 0.14736 |
| S100B | plate | 1.330451 | 0.712268 | 1.867908 | 0.063615 |
| SFTPD | (Intercept) | 0.389319 | 0.220847 | 1.762843 | 0.079848 |
| SFTPD | sex | -0.06576 | 0.211303 | -0.31119 | 0.756062 |
| SFTPD | age | -0.08288 | 0.04341 | -1.90911 | 0.058049 |
| SFTPD | psen1 | -0.00644 | 0.26451 | -0.02436 | 0.980596 |
| SFTPD | plate | -0.13766 | 0.235981 | -0.58337 | 0.560471 |
| SLIT2 | (Intercept) | 0.175537 | 0.175273 | 1.001507 | 0.318104 |
| SLIT2 | sex | 0.173481 | 0.184585 | 0.939841 | 0.348725 |
| SLIT2 | age | 0.009709 | 0.025303 | 0.383703 | 0.701711 |
| SLIT2 | psen1 | -0.30877 | 0.221932 | -1.39127 | 0.166088 |
| SLIT2 | plate | -0.45887 | 0.183884 | -2.49542 | 0.013601 |
| SNCA | (Intercept) | 1.188366 | 0.411841 | 2.885498 | 0.004451 |
| SNCA | sex | -0.5993 | 0.38467 | -1.55797 | 0.121228 |
| SNCA | age | -0.23618 | 0.08386 | -2.81637 | 0.005473 |
| SNCA | psen1 | 0.498416 | 0.4968 | 1.003252 | 0.317264 |
| SNCA | plate | -0.47622 | 0.442492 | -1.07622 | 0.283457 |
| SOD1 | (Intercept) | 0.350245 | 0.243934 | 1.435818 | 0.153019 |
| SOD1 | sex | -0.12367 | 0.227841 | -0.54277 | 0.588046 |
| SOD1 | age | -0.08201 | 0.049671 | -1.65097 | 0.100718 |
| SOD1 | psen1 | 0.349135 | 0.294256 | 1.186502 | 0.237194 |
| SOD1 | plate | -0.17097 | 0.262089 | -0.65233 | 0.515129 |
| SQSTM1 | (Intercept) | 0.130666 | 0.185209 | 0.705506 | 0.481528 |
| SQSTM1 | sex | -0.38943 | 0.172989 | -2.25118 | 0.025744 |
| SQSTM1 | age | -0.04726 | 0.037713 | -1.25318 | 0.211978 |
| SQSTM1 | psen1 | 0.336554 | 0.223416 | 1.506405 | 0.133947 |
| SQSTM1 | plate | 0.260689 | 0.198993 | 1.31004 | 0.192072 |
| TAFA5 | (Intercept) | 0.127943 | 0.306031 | 0.418074 | 0.676457 |
| TAFA5 | sex | 0.33401 | 0.304297 | 1.097648 | 0.274018 |
| TAFA5 | age | -0.08887 | 0.054421 | -1.63305 | 0.104438 |
| TAFA5 | psen1 | 0.31612 | 0.372054 | 0.849663 | 0.39679 |
| TAFA5 | plate | -0.10676 | 0.326664 | -0.32682 | 0.744235 |
| TARDBP | (Intercept) | 0.137675 | 0.193382 | 0.711935 | 0.477548 |
| TARDBP | sex | -0.2736 | 0.180623 | -1.51474 | 0.131822 |
| TARDBP | age | -0.11379 | 0.039377 | -2.88981 | 0.004393 |
| TARDBP | psen1 | 0.348597 | 0.233275 | 1.49436 | 0.137063 |
| TARDBP | plate | 0.515932 | 0.207774 | 2.483136 | 0.014061 |
| TIMP3 | (Intercept) | 0.870934 | 0.427531 | 2.037124 | 0.043296 |
| TIMP3 | sex | -0.21535 | 0.399325 | -0.53927 | 0.590453 |
| TIMP3 | age | -0.10864 | 0.087055 | -1.24795 | 0.213884 |
| TIMP3 | psen1 | -2.83269 | 0.515727 | -5.49262 | 1.54E-07 |
| TIMP3 | plate | 0.140911 | 0.45935 | 0.306762 | 0.759426 |
| VEGFA | (Intercept) | -0.41285 | 0.123461 | -3.34396 | 0.00103 |
| VEGFA | sex | 0.217251 | 0.117316 | 1.851842 | 0.065903 |
| VEGFA | age | 0.13487 | 0.024598 | 5.483068 | 1.61E-07 |
| VEGFA | psen1 | -0.20641 | 0.147892 | -1.39566 | 0.164762 |
| VEGFA | plate | -0.16034 | 0.132026 | -1.21448 | 0.226365 |
| VSNL1 | (Intercept) | -0.08022 | 0.271383 | -0.29559 | 0.767931 |
| VSNL1 | sex | -0.26051 | 0.26736 | -0.97437 | 0.331354 |
| VSNL1 | age | -0.0244 | 0.049582 | -0.49215 | 0.623295 |
| VSNL1 | psen1 | 0.688001 | 0.32823 | 2.096091 | 0.037658 |
| VSNL1 | plate | 0.335239 | 0.289771 | 1.15691 | 0.249044 |

**Supplementary Table 5.** Table of NULISA panel results.
